# Common growth rules shape the lateral and median nectaries of *Arabidopsis*

**DOI:** 10.64898/2026.12.05.771633

**Authors:** Andrea Gómez-Felipe, Kaitlyn Wong, Aaralyn Johnson, Melissa Kosty, Jeff A. Long, Daniel Kierzkowski, Lachezar A. Nikolov

## Abstract

Floral nectaries reward pollinators with nectar, yet their development is poorly understood. In *Arabidopsis thaliana*, two lateral and four median nectaries form at stamen bases in an invariant arrangement, although gland shape and median nectary number vary between flowers and accessions. Live imaging, 3D segmentation and lineage tracking show that both types share common growth rules: epidermal cells divide infrequently and anticlinally and enlarge several-fold, whereas subepidermal parenchyma cells divide more often and in multiple orientations, driving the increase in cell number. Nectarostomata form adjacent to one another, breaking the one-cell-spacing rule. A recombineered reporter shows that CRABS CLAW (CRC) accumulates in the medial receptacle before the carpel, then laterally; these regions coalesce into a ring-shaped nectary domain. Although *crc* mutants lack nectaries, CRC promoter activity persists in this domain in some reporter lines, indicating that domain positioning, unlike outgrowth, does not require functional CRC protein. The domain forms in *shatterproof1 shatterproof2* mutants, but fewer median nectaries develop. These findings provide a cellular framework for nectary organogenesis and genetically separate domain positioning from outgrowth.

## Introduction

To attract pollinators and ensure repeated visitation, which is essential for plant reproductive success, plants produce sugary rewards in specialized secretory structures called nectaries (Nicolson et al., 2007; Roy et al., 2017). Broadly distributed across angiosperms, floral nectaries exhibit remarkable diversity in structural organization, position within the flower, and mechanism of nectar secretion (Bernardello, 2007; Davis et al., 1998; Liao et al., 2025). In *Arabidopsis thaliana*, nectaries are glandular organs located at the base of the flower (Smyth et al., 1990; Davis, 1994). Sugars delivered to the nectaries are processed and modified inside specialized nectary parenchyma cells, which produce hexose-rich nectar that is secreted through modified stomata (nectarostomata) on the nectary epidermis (Lin et al., 2014; Roy et al., 2017). *Arabidopsis* flowers develop two morphologically and functionally distinct nectary types: two lateral nectaries, which are larger and responsible for most nectar production, and four median nectaries, which are smaller and secrete little to no nectar (Davis et al., 1998; Kram et al., 2009). The distinct organ identity of nectaries, their specialized cell types, and the contrast in form and function between lateral and median glands provide an opportunity to explore how the gene expression programs controlling cell type specification and differentiation and local cellular behaviors collectively give rise to organ-specific development.

Genetic studies in *Arabidopsis* have identified several key regulators of nectary development. These include CRABS CLAW (CRC), a YABBY family transcription factor that also contributes to gynoecium development and floral meristem termination (Alvarez and Smyth, 1999; Bowman and Smyth, 1999; Orashakova et al., 2009). *CRC* is the earliest known marker of nectary formation, with transcripts detectable in the presumptive nectary domain from floral stage 6 onward (Bowman and Smyth, 1999). Functional data in *Petunia* (Lee et al., 2005a; Morel et al., 2018), *Nicotiana* (Lee et al., 2005a), melon (Tan et al., 2026), and *Cleome* (Carey et al., 2023) indicate that CRC function in nectary development is conserved in several core eudicot lineages, although it is not universally required among eudicots (Katzer et al., 2025). Loss of *CRC* function results in complete nectary absence, yet constitutive *CRC* expression does not produce ectopic nectaries, demonstrating that *CRC* is necessary but not sufficient for nectary formation (Bowman and Smyth, 1999; Baum et al., 2001). Work in *Petunia* and *Arabidopsis* also highlights the importance of the C-lineage MADS-box genes (*AGAMOUS* (*AG*), *SHATTERPROOF1* (*SHP1*) and *SHATTERPROOF2* (*SHP2*)) in nectary formation (Morel et al., 2018).

Despite recent progress in characterizing the morphological and genetic basis of nectary formation, fundamental aspects of nectary development remain poorly understood. Nectary domain establishment and the role of the key nectary regulator CRC in this process are unclear. Furthermore, how lateral and median nectaries grow and differentiate as distinct structures and how growth differs between nectary tissue layers is not known. Recent advances in live-cell imaging with 3D reconstruction offer powerful tools to address these questions (Strauss et al., 2022; Silveira et al., 2025).

In this study, live imaging coupled with quantitative 3D analysis uncovered cell-layer-specific growth dynamics, shared by the lateral and median nectaries: infrequent anticlinal divisions and pronounced cell enlargement in the epidermis, greatest at the nectary base, alongside sustained proliferation of the nectary parenchyma. Using a BAC-recombineered CRC reporter, we characterized CRC protein dynamics *in planta* from the onset of floral development through anthesis, revealing that CRC protein accumulation in the nectary precedes CRC accumulation in the carpel and defines a ring-shaped nectary domain outside of the stamen whorl. Reporter analysis in *crc* and *shp1 shp2* mutants further separates the positioning of this domain from its outgrowth. These results provide a comprehensive quantitative view of the cellular behaviors that drive nectary development.

## Results

### *Arabidopsis* nectaries are invariant in position and develop in a stereotyped sequence, but vary in shape and number

To characterize nectary development in *Arabidopsis thaliana*, we performed a detailed phenotypic analysis of L*er*-0 nectaries along the main inflorescence at anthesis, when nectaries are fully developed and actively secrete nectar (Figs 1A, S1). Each flower typically bore two lateral nectaries, resembling large protuberances at the bases of the short stamens (Figs 1B and 1E), and four median nectaries at the bases of the long stamens, which were smaller and more tapered (Fig. 1F). Lateral nectaries fell into three morphological categories (Fig. 1E): a single large protuberance, representing the predominant form (92.9% of nectaries; *n* = 548 nectaries from 274 flowers in 7 plants); an emarginate protuberance with a shallow notch (5.7%); and a bifid or bilobed protuberance, divided into two parts, which was rare (1.5%; the two classes pooled). These morphological variants showed no positional trend along the inflorescence, indicating that nectary shape is independent of flower position or developmental order. Lateral nectaries emerged from a flat region between floral stages 8 and 9 (Fig. 1C; staging after Smyth et al., 1990), were clearly visible as outgrowths by stages 10–11 (Fig. 1D), and reached a fully functional form by anthesis (Fig. 1E). Median nectaries appeared later, at stages 11–12, and were uniformly elongated (Fig. 1F). Most flowers (93.8%) developed four median nectaries, two on each of the adaxial and abaxial sides of the flower, each associated with a long stamen, while a small fraction (6.2%) formed fewer than four median nectaries.

**Fig. 1.**
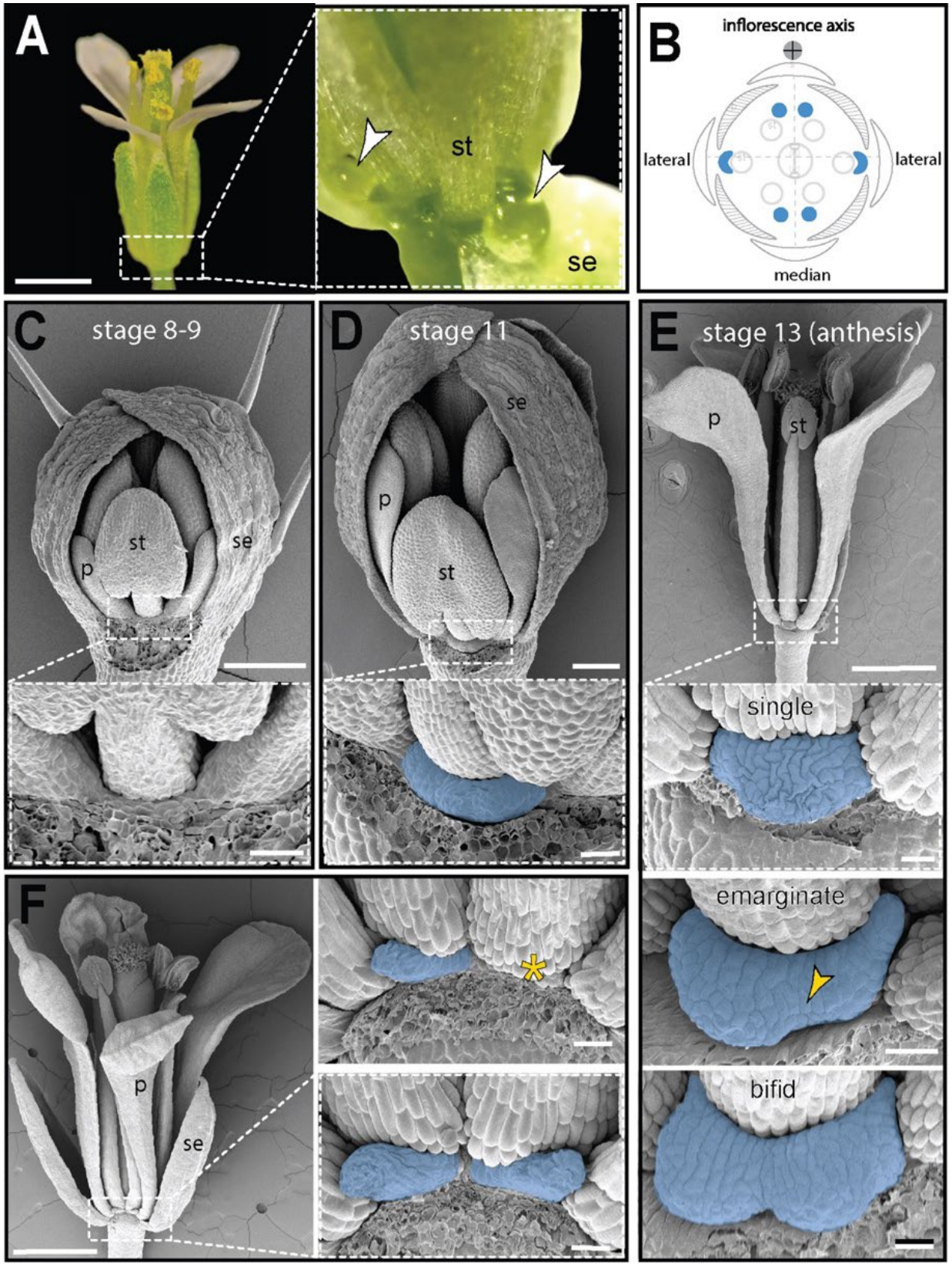
Morphological variation of *Arabidopsis thaliana* nectaries. (A) Wild-type *A. thaliana* L*er*-0 flower at anthesis, with nectar droplets (white arrowheads) at the base of the flower. (B) Floral diagram showing the positions of the two lateral nectaries and four median nectaries (blue). (C–E) Scanning electron micrographs (SEMs) of lateral nectary development from stages 8–9 to stage 13 (anthesis). (C) Stage 8–9 flower bud with one lateral sepal removed, exposing the region where a lateral nectary will form. (D) Stage 11 flower bud showing lateral nectary outgrowth (false blue color). (E) Flower at anthesis (sepals removed) with a mature lateral nectary (blue) at the base of the short stamen filament; close-ups below show the three morphologies: a single large protuberance (most common), an emarginate protuberance with a shallow notch (yellow arrowhead) and a bifid protuberance (rare). (F) SEMs of the median nectaries at the base of the long stamens at anthesis, with a close-up in the lower panel; a flower lacking one median nectary (yellow asterisk) is shown in the upper panel close-up. se, sepal; p, petal; st, stamen. Scale bars: (A) 1 mm; (C, D) 100 µm, insets 20 µm; (E, F) 500 µm, insets 20 µm.

We performed a similar analysis in the Col-0 accession (n = 100 flowers from 5 plants; Fig. S1). The arrangement of the glands at the receptacle was the same as in L*er*-0 and every flower bore two lateral nectaries (Fig. S1). The morphology and frequency of lateral nectary variants differed between accessions: scored per nectary, 58.0% of the Col-0 lateral nectaries were a single protuberance and 42.0% were divided into two separate lobes (bilobed nectaries), a morphology that was very rare in L*er*-0 (Figs S1B and S1C). Four median nectaries were present in 80% of the scored Col-0 flowers. We did not notice an association between flower position and nectary morphology. Together, these observations indicate that the position and arrangement of nectaries are stereotypic in both accessions but there is natural variation in lateral nectary shape and median nectary number.

### Common growth rules based on epidermal cell expansion and parenchyma cell proliferation shape the lateral and the median nectaries

To characterize the growth dynamics underlying lateral and median nectary development, we combined time-lapse live imaging with 3D segmentation and cell tracking (Figs 2, 3, S2–S5). The relatively small size of nectaries and their short developmental window made it possible to capture their development from a small group of founder cells to a gland with differentiated nectarostomata over 72 h, enabling precise quantification of growth dynamics in the epidermal layer and the subepidermal nectary parenchyma cells at cellular resolution. Growth dynamics were comparable across three biological replicates for both the lateral and median nectaries (Fig. S2), and despite differences in final shape, both nectary types followed similar trends in cell growth parameters (Figs 2, 3, S2–S5).

**Fig. 2.**
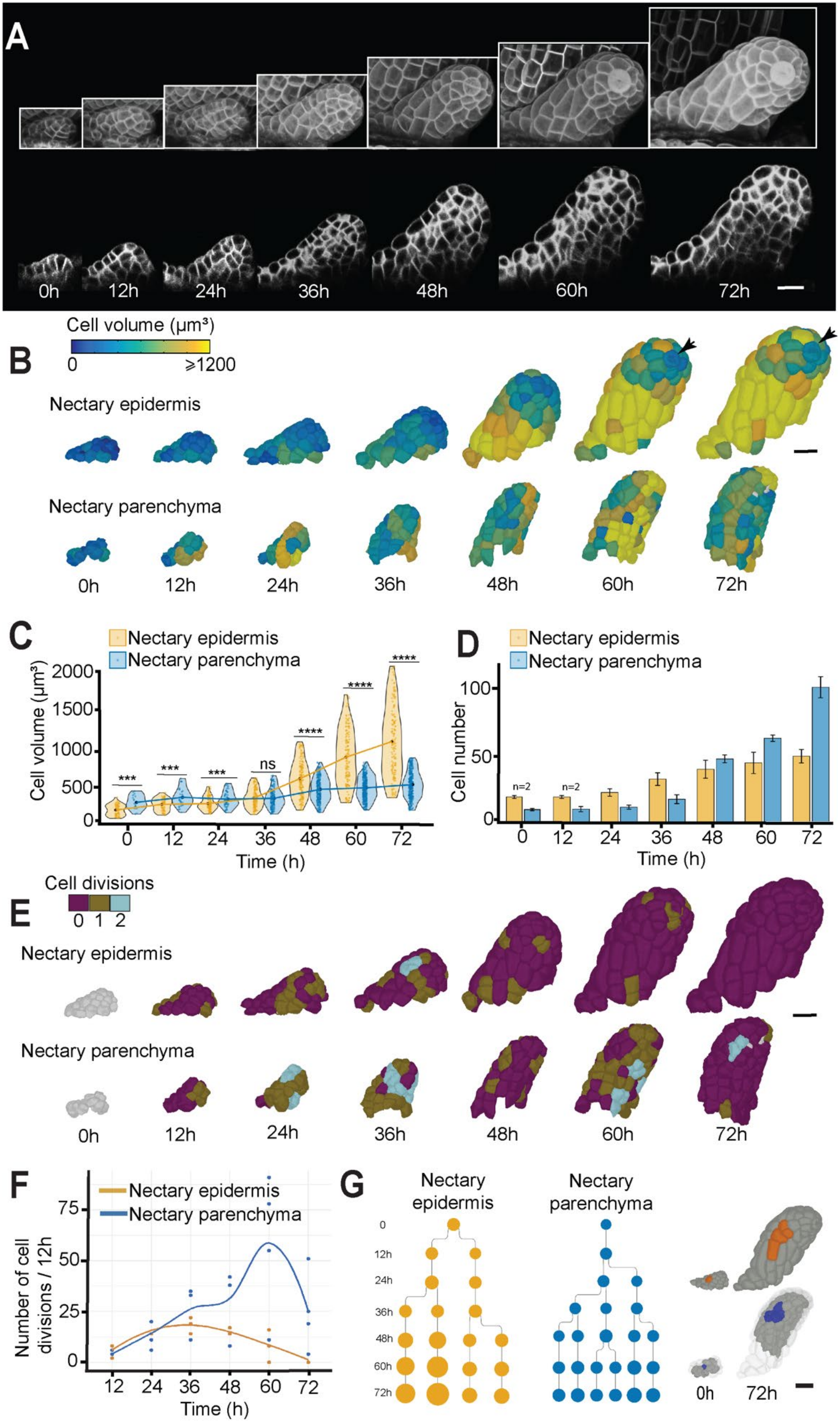
Median nectary growth dynamics at cell resolution. (A) Maximal projections (*top*) and digital cross-sections (*bottom*) of time-lapse confocal images of a representative median nectary over 72 h. (B) Volume dynamics of the nectary epidermis and subepidermal nectary parenchyma cells, showing distinct volumetric changes between the two cell layers. Cell volume (C) and cell number (D) over the recorded developmental window. Mean cell volume increases more in the epidermis, whereas cell number increases more in the nectary parenchyma. Violin plots (C) show the distribution of individual cell measurements (orange and blue dots), with black dots indicating mean values; bar plots (D) show mean cell number per time point. Statistical differences between the nectary epidermis and nectary parenchyma (C) at each time point were assessed using the Wilcoxon rank-sum test with Benjamini–Hochberg correction for multiple comparisons (*** p ≤ 0.001, **** p ≤ 0.0001, ns p > 0.05). Cell numbers (D) were compared by two-way ANOVA with time point and cell layer as factors; the time x layer interaction was significant (F(6,26) = 13.3, p < 0.0001), indicating that the two layers differ in how cell number changes over the time course. (E) Cell division number and patterns in the nectary epidermis and subepidermal parenchyma. Epidermal cell divisions peak earlier and are less frequent than those in the nectary parenchyma. (F) Average cell division number per time interval across three biological replicates (dots), with epidermal divisions peaking between 24–48 h and parenchyma divisions peaking between 48–72 h. (G) Lineage tracing of representative nectary epidermal (orange) and parenchyma (blue) cell lineages, illustrating differences in cell volume and division frequency between the two cell types. Disks represent individual cells, with disk size proportional to absolute cell volume; gray lines indicate lineage relationships, with branch points marking cell division events. Confocal imaging snapshots of the first and last time points are shown to the right. Images in (A), (B), and (E) show a representative median nectary; quantifications in (C), (D), and (F) are based on three biological replicates. Black arrows indicate the nectarostomata guard cells (B). Scale bars: 20 µm.

The development of the median nectary that we captured could be traced back to an average of 19 ± 2 epidermal cells (mean ± SD cell volume 186 ± 70 µm³) and 10 ± 3 subepidermal cells (mean ± SD cell volume 288 ± 93 µm³) (Figs 2A–D), while the lateral nectary arose from an average of 51 ± 7 epidermal (mean ± SD volume 220 ± 67 µm³) and 26 ± 6 subepidermal founder cells (mean ± SD volume 290 ± 84 µm³) (Figs 3A–D). Over 72 h, epidermal cell volume increased approximately 4- to 6-fold in both nectary types (final mean volumes: lateral nectary epidermis 847 µm³, median nectary epidermis 1,095 µm³), while nectary parenchyma cell volume increased approximately 2-fold (final mean volumes: lateral nectary parenchyma 582 µm³, median nectary parenchyma 523 µm³) (Figs 2C, 3C). Epidermal cells were thus initially smaller than parenchyma cells and became larger from 48 h onward. Parenchyma cell volumes were more uniform than those of epidermal cells at the end of the developmental window, suggesting coordinated growth among parenchyma cells or growth constraint imposed by the overlying epidermal layer. Within the epidermal layer, cell volume varied spatially: the largest cells were located at the nectary base, with a cap of smaller cells at the tip (Figs 2B, 3B).

**Fig. 3.**
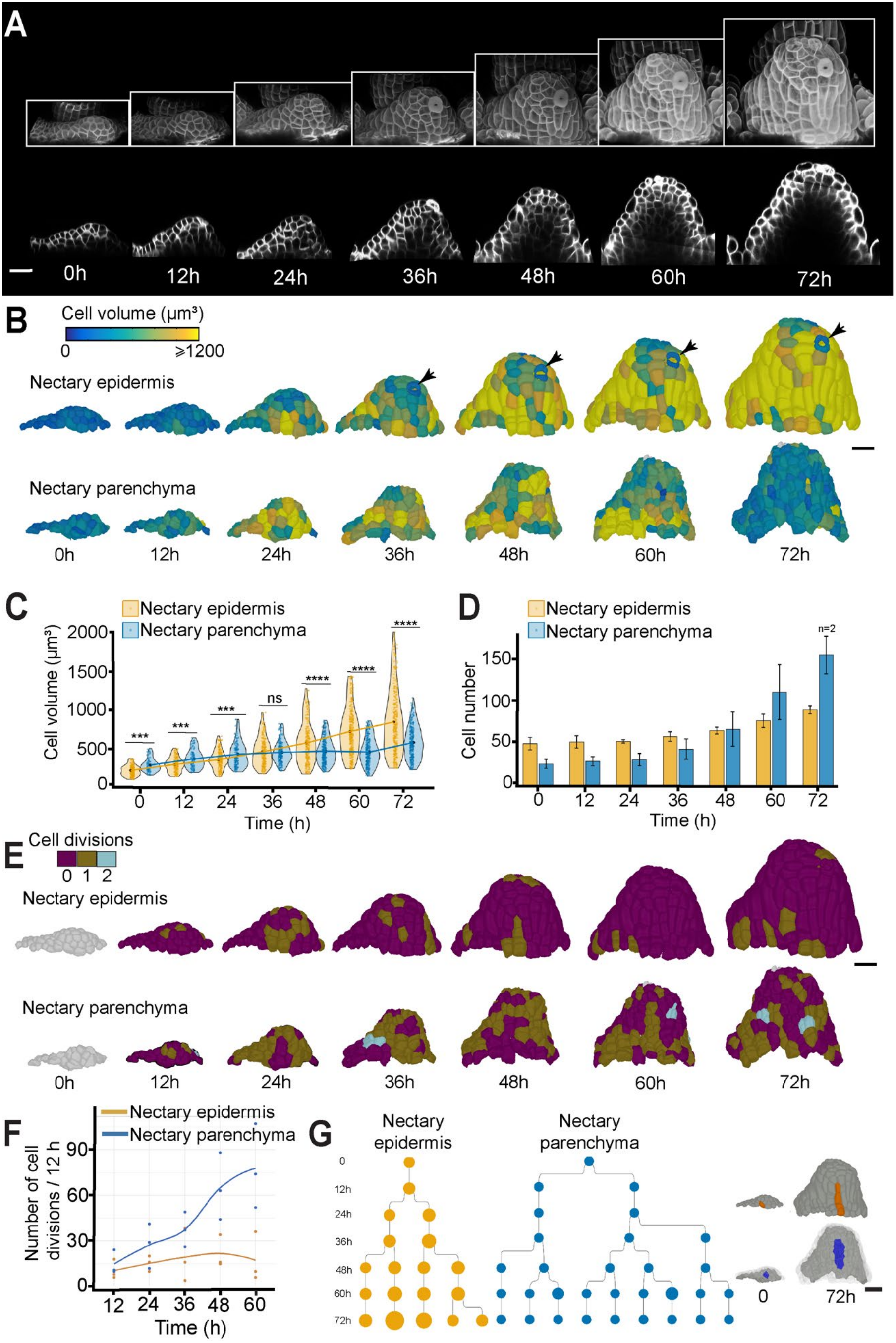
Lateral nectary growth dynamics at cell resolution. (A) Maximal projections (top) and digital cross-sections (bottom) of time-lapse confocal images of a representative lateral nectary over 72 h. (B) Volume heatmaps of nectary epidermal cells and subepidermal parenchyma cells. (C) Cell volume and (D) cell number over the recorded developmental window, showing a greater increase in mean cell volume in the epidermis and a greater increase in cell number in the nectary parenchyma. Violin plots (C) show the distribution of individual cell volume measurements (orange and blue dots), with black dots indicating mean values; bar plots (D) show mean cell number per time point for the nectary epidermis and parenchyma; values at 60 and 72 h refer to the segmented region only (see Methods). Statistical differences between cell layers at each time interval (C) were assessed using the Wilcoxon rank-sum test with Benjamini–Hochberg correction for multiple comparisons (*** p ≤ 0.001, **** p ≤ 0.0001, ns p > 0.05). Cell numbers (D) were compared by two-way ANOVA with time point and cell layer as factors; the time x layer interaction was significant (F(6,27) = 9.71, p < 0.0001), indicating that the two layers differ in how cell number changes over the time course. (E) Cell division heatmaps for the nectary epidermis and subepidermal parenchyma. Epidermal cell divisions occur at a steady rate and are less frequent than those in the parenchyma, where divisions increase from about 36 h. (F) Average number of cell divisions in the nectary epidermis and parenchyma over time, based on three biological replicates (dots). (G) Lineage tracing of representative nectary epidermal (orange) and parenchyma (blue) lineages, illustrating differences in cell volume and division frequency between the two cell types. Circle size corresponds to absolute cell volume; gray lines indicate lineage relationships, with branch points marking cell division events. Confocal imaging snapshots of the first and last time points are shown to the right. Images in (A), (B), and (E) show a representative lateral nectary; quantifications in (C), (D), and (F) are based on three biological replicates. Black arrows indicate the nectarostomata guard cells (B). Scale bars: 20 µm.

To examine the dynamics of cell expansion more closely, we calculated growth rates as fractional volume increase and fractional cell area expansion over consecutive 12-h intervals (T*_i+1_* – T*_i_*) (Figs S3, S4C–D, S5C–D). Both metrics were higher in parenchyma cells than in epidermal cells at most intervals and were never significantly lower. Cell areas increased in both the epidermis and the parenchyma of the lateral (Fig. S4A,B) and median (Fig. S5A,B) nectaries, consistent with the steady increase in absolute volume (Figs 2B–C, 3B–C). In the median nectary, cell area and cell area expansion followed a similar uniform pattern, except for a slight peak of area expansion around 48 h in epidermal cells (Fig. S5C,D).

We next examined cell division number and patterns to assess the contribution of cell proliferation to nectary growth (Figs 2E–F, 3E–F). Epidermal cells divided exclusively anticlinally, maintaining a single cell layer, while division planes in parenchyma cells varied (Fig. S6). Both layers showed a gradual increase in cell number throughout development, with epidermal cells dividing less frequently than parenchyma cells (Figs 2F, 3F). In the median nectary, mean epidermal cell number increased 2.5-fold (from 19 to 49 cells) over 72 h, while parenchyma cell number increased 10-fold (from 10 to 100 cells) (Fig. 2D–F). A similar trend was observed in the lateral nectary: epidermal cell number increased 1.8-fold (from 51 to 91 cells), while parenchyma cell number increased 6-fold (from 26 to 157 cells) (Fig. 3D–F). Because the innermost cells of the lateral nectary could not be segmented at 60 and 72 h (see Methods), cell numbers for this nectary at these time points are minimum estimates. In the median nectary, epidermal division rates peaked at approximately 36 h, whereas parenchyma division rates peaked later at around 60 h, revealing a temporal shift from epidermal to parenchymal proliferation (Figs 2E–F). In contrast, the lateral nectary exhibited a steady division rate in the epidermis, while division rates in the parenchyma cells increased at approximately 36 h (Figs 3E–F). Individual cell lineage reconstructions corroborated these findings, showing that parenchymal lineages are more branched than epidermal lineages, producing a greater number of smaller cells (Figs 2G, 3G).

Together, these results demonstrate that nectary growth reflects distinct contributions from the two cell layers: epidermal cells enlarge substantially and divide infrequently, whereas the parenchyma maintains smaller cell volumes through more frequent divisions and serves as the primary driver of cell number increase at later developmental stages. Despite differences in initiation timing, final size, and morphology, lateral and median nectaries share these same developmental principles, suggesting that the combination of epidermal cell enlargement and parenchyma cell proliferation is a feature shared by lateral and median nectary organogenesis, independent of final organ shape.

### Nectarostomata often form adjacent to one another

Our time-lapse imaging also captured development of nectarostomata: specialized, constitutively open stomata that provide an exit route for secreted nectar and represent the third cell type present in the nectary. Nectarostomata composed of two guard cells formed near the nectary tip through a stereotypical symmetric division of a guard mother cell (GMC) (Figs 2A,B, 3A,B, 4). In all four stomatal lineages in which the preceding division was captured, the GMC arose from an asymmetric division of a meristemoid mother cell (MMC) (Fig. 4A). In these lineages, we observed adjacent GMCs sharing a cell wall differentiating into guard cells, resulting in two stomata touching each other and breaking the one-cell-spacing rule, which postulates that they cannot share a cell wall (Nadeau and Sack, 2002). The adjacent stomata were not the immediate descendants of the same MMC, indicating that they arose in separate stomatal lineages and that the signals that normally keep neighboring lineages apart are weakened or overridden in the nectary epidermis. Adjacent stomata were also observed in Col-0 nectaries (Figs S1B,C, 4B).

**Fig. 4.**
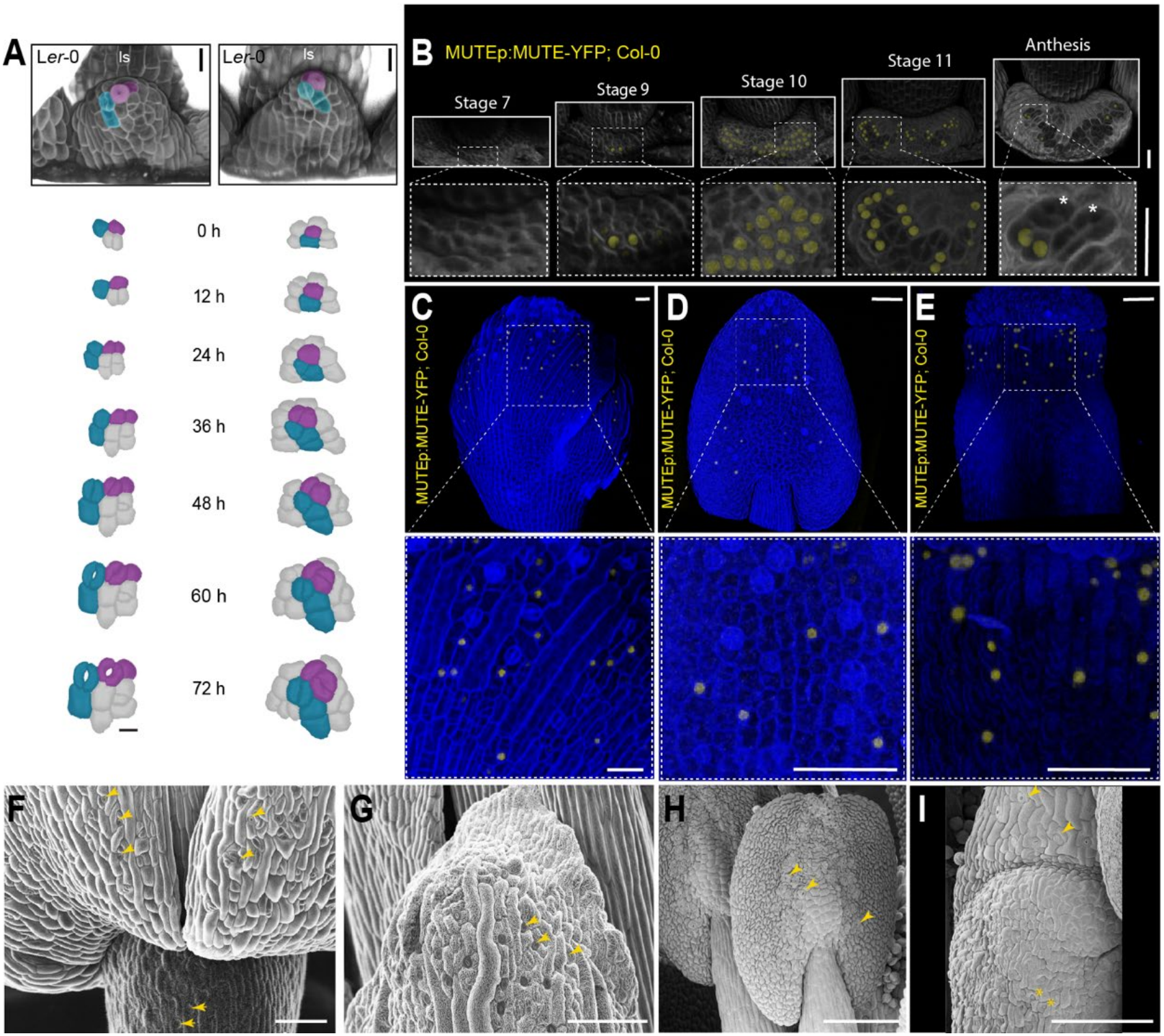
Guard mother cells are specified adjacent to one another in the nectary. (A) Lineages of representative stomata and adjacent cells from two lateral nectary glands in the L*er*-0 background tracked in a 4D time-lapse. Upper panels: 3D overviews at 72h with two nectarostomata lineages highlighted in blue and purple, respectively (surrounding cells in grey). Lower panels: lineage tracing of the same cells at 12 h intervals, showing the asymmetric division that precedes GMC formation and the symmetric division that generates the guard cell pair. Note that the two guard complexes are in direct contact with one another. ls, lateral stamen. (B) MUTEp:MUTE-YFP reporter dynamics (yellow) in Col-0 in the developing nectary from stage 7 to anthesis. The upper row depicts lateral nectary overviews and lower row shows magnifications of the boxed regions. Cell walls visualized with FM4-64 (grey). MUTE is first detected at stage 9, as the gland begins to bulge, and MUTE-positive cells continue to appear until anthesis. White asterisks mark two adjacent nectarostomata sharing a wall. MUTEp:MUTE-YFP reporter in the sepal (C), anther (D) and the style (E), where guard cell precursors are separated by other epidermal cells. Cell walls stained with FM4-64 (blue). (F) SEM of the sepal bases and the pedicel at anthesis. Arrowheads mark developed stomata. (G) SEM of the sepal tip in L*er*-0, with stomata developing on the abaxial surface of the organ but not along the sepal edge. (H) Stomata complexes develop at the boundary between the anther connective and the thecae in L*er*-0. (I) Stomata develop on the style in L*er*-0 at anthesis (yellow arrowheads); stomata later develop on the exocarp of the carpel valves (yellow asterisks). Scale bars: (A–E) 20 µm; (F–I) 100 µm.

To gain further insight into nectarostomata development, we examined the MUTEp:MUTE-YFP reporter (in the Col-0 background), which marks the transition to GMC fate and the commitment to a symmetric division (Pillitteri et al., 2007; Adrian et al., 2015; Gong et al., 2023), from floral stage 7 to anthesis (Fig. 4B–E). In the lateral nectary, MUTE was first detected at stage 9, during the onset of nectary outgrowth. MUTE-positive cells were present at later stages of development and until anthesis (Fig. 4B). Adjacent MUTE-positive cells were frequent, consistent with the adjacent stomatal complexes seen in the Col-0 nectary, showing how two guard mother cells can be specified next to one another (Fig. 4B). The adjacent stomata configuration appears to be specific to the nectary rather than a general feature of the floral epidermis. MUTE-positive cells on the abaxial sepal epidermis, the epidermis between the anther connective and the thecae, and the epidermis of the style in this reporter line were scattered and separated from one another by at least one other cell, consistent with the spacing rule observed in leaves (Figs 4C–E; Nadeau and Sack, 2002). As expected, we did not observe adjacent stomata sharing a cell wall in the mature epidermis of different regions of the sepal, stamen connective, style or the pedicel (Figs 4F–I). Collectively, these observations show that despite their morphological similarity to stomata, nectarostomata exhibit unique developmental characteristics that are likely under organ-specific developmental control.

### CRC marks the nectary anlage prior to outgrowth and its domain expands to form a nectary ring

To associate nectary morphological changes with the developmental dynamics of the earliest known marker of nectary formation, we generated a recombineered fluorescently tagged translational CRC reporter (CRC::2xYPet) encompassing the entire gene and its putative regulatory elements. The reporter fully complemented nectary formation in the *crc-2* mutant, indicating that the CRC fusion is functional and retains CRC activity. CRC accumulation was first detectable in the subepidermal cell layer at the flanks of the medial stamen primordia during late floral stage 5, prior to any detectable protein accumulation in the carpel primordia (Figs 5A–B). By early stage 6, CRC extended to a few cells beneath the lateral stamen primordia, while accumulation in the medial domain formed a row of CRC-positive cells (Fig. 5C,H). CRC also marked the two lateral axes of the incipient carpel primordia, spanning both the epidermal and subepidermal layers, and expanded further by late stage 6 (Figs 5C–D). By stage 7, the lateral and medial CRC domains coalesced to form a nectary domain as a continuous ring (Fig. 5E,I). In the carpel, CRC was broadly detected across the epidermal layer, except at the carpel tip prior to postgenital fusion, and this pattern persisted until stage 9, when CRC began to recede from the inner cell layers and incipient replum (Figs 5E, G, S7). By stage 9, CRC was visible in the already apparent nectary outgrowths (Fig. 5G) and persisted until anthesis and beyond (Figs 5J–L). Outgrowths were most pronounced in the lateral and medial domains, where they gave rise to the lateral and the median nectaries. A circumferential band of CRC connecting the nectary outgrowths extended through both the epidermal and inner cell layers (Figs 5I–L). From stage 10 onward, the nectaries appeared as two horseshoe-shaped structures in the lateral domain, interrupted at the medial plane (Figs 5K–L). In summary, CRC marks the nectary anlage in the medial axis at late stage 5 prior to visible nectary outgrowth, and it precedes accumulation in the carpel primordia. CRC protein accumulation in the medial axis also precedes that in the lateral axis before the two domains coalesce at stage 7 to form a ring-shaped nectary domain comprising two semicircular segments. Subsequent elaboration of the mid-portions of each segment gives rise to the lateral nectaries, while their flanks become the median nectaries.

**Fig. 5.**
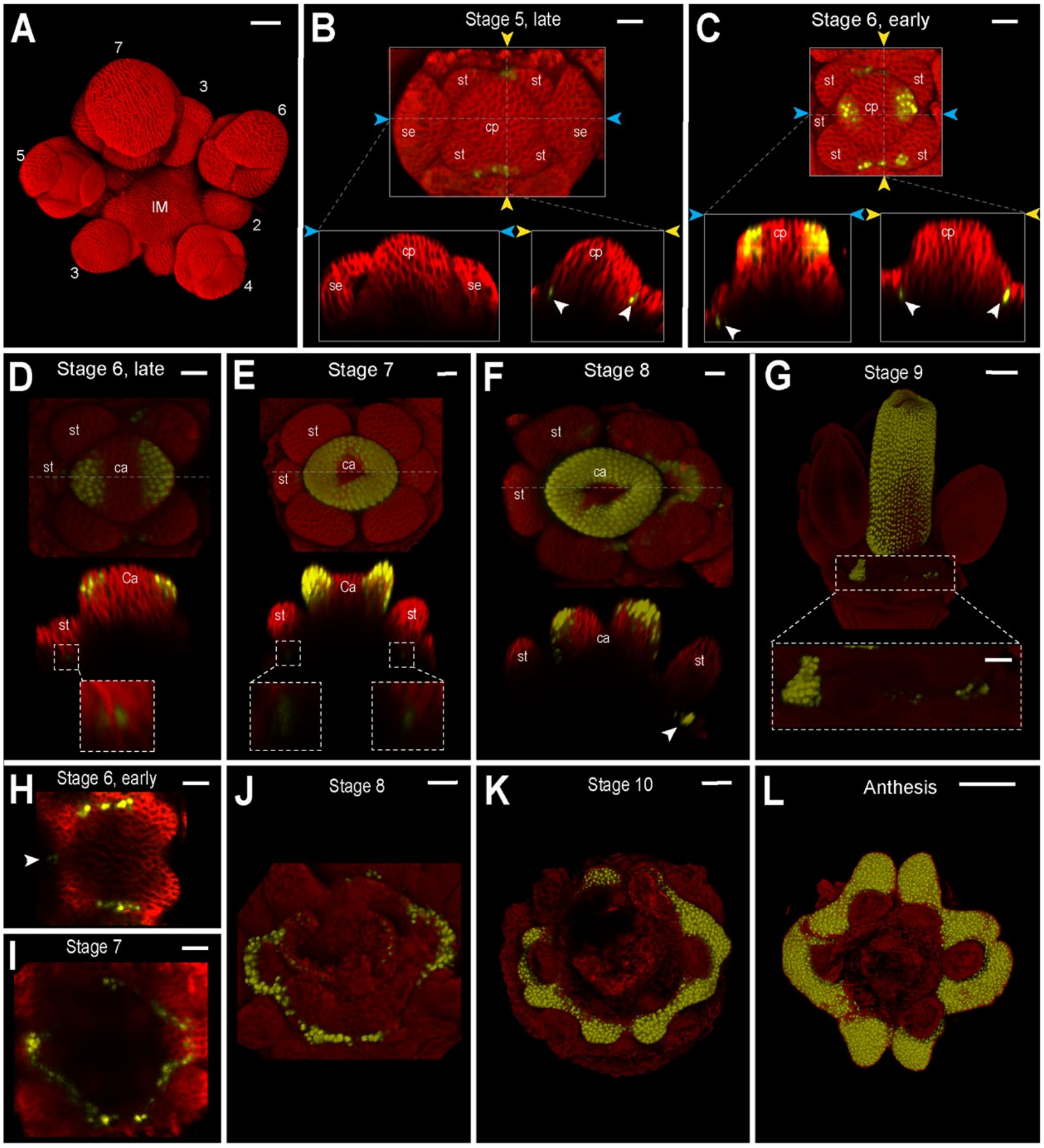
Spatiotemporal dynamics of CRC protein accumulation during floral development reveal progressive expansion to a nectary ring domain. Confocal images of a recombineered CRC::2xYPet translational reporter (yellow); cell walls stained with FM4-64 (red). (A) Top view of the inflorescence meristem (IM) and the youngest floral stages; numbers indicate floral stage. CRC is undetectable prior to stage 5. (B) Floral bud at late stage 5, with two medial sepals removed. Surface view (top) showing initial CRC in the medial regions at the bases of the medial stamen primordia. Optical longitudinal sections through the lateral axis (bottom left, no CRC visible) and through the medial axis (bottom right, CRC near the base of the medial (long) stamen primordia, white arrowheads). Blue and yellow arrowheads indicate the axes of the optical cross-sections. (C) Floral bud at early stage 6, when CRC commences in the carpel primordia. Optical longitudinal sections (bottom) show CRC at the base of the stamens (white arrowheads). (D) Floral bud at late stage 6. Optical longitudinal section showing CRC at the base of the short stamens (bottom, dotted box). (E) Floral bud at stage 7, showing expansion of CRC in the carpel and at the base of the short stamens (bottom, dotted boxes). (F) Floral bud at stage 8, showing CRC at the base of the short stamens (white arrowhead). (G) Floral bud at stage 9, lateral view, with two medial (long) stamens, one lateral (short) stamen, and sepals removed. CRC is visible in the carpel and nectaries; boxed region shows CRC in the median and lateral nectaries. (H–L) Top views of the nectaries showing progressive expansion of CRC from early stage 6 through anthesis, forming a ring domain at the receptacle (carpels and stamens were removed). Inflorescence meristem (IM), sepal (se), stamen (st), carpel (ca), carpel primordia (cp). Scale bars: 50 µm (A, G, K); 20 µm (B–F, G [inset], H–J); 100 µm (L).

### *CRC* promoter activity marks the nectary domain independently of CRC function

The formation of a ring-shaped nectary domain marked by CRC is the earliest hallmark of nectary development. All loss-of-function *crc* mutants lack nectaries (Bowman and Smyth, 1999), but it is unclear whether this results from a failure to position the nectary domain, defects in its maintenance, or the absence of cell proliferation and outgrowth. To distinguish between these possibilities, we generated a transcriptional reporter consisting of the entire intergenic region upstream of the *CRC* start codon and characterized GUS reporter activity in wild-type (L*er*-0) and *crc-1* mutant plants, which produce a non-functional CRC protein (Figs 6A–B; Bowman and Smyth, 1999). Wild-type *pCRC:GUS* expression was consistent across 20 independent insertion lines and indistinguishable from the translational BAC reporter, demonstrating that the major regulatory elements controlling *CRC* expression reside within the upstream intergenic region (Fig. 6A). In the *crc-1* mutant background, faint GUS activity was detected in the region corresponding to the nectary domain, and persisted until anthesis, in 10 of 36 independent insertion lines (14 lines showed no *GUS* signal, and 12 showed faint staining restricted to the early carpels), but no nectary outgrowth was observed in any line (Fig. 6B). These results indicate that the *CRC* promoter is activated at its normal position in the absence of functional CRC protein, and that CRC function is required for subsequent outgrowth. Time-lapse imaging of developing *crc-2* mutant flowers (n = 3) over a 36-hour developmental window supported this requirement, revealing very few cell divisions and no outgrowth in the region corresponding to the wild-type nectary domain (Fig. 6C).

**Fig. 6.**
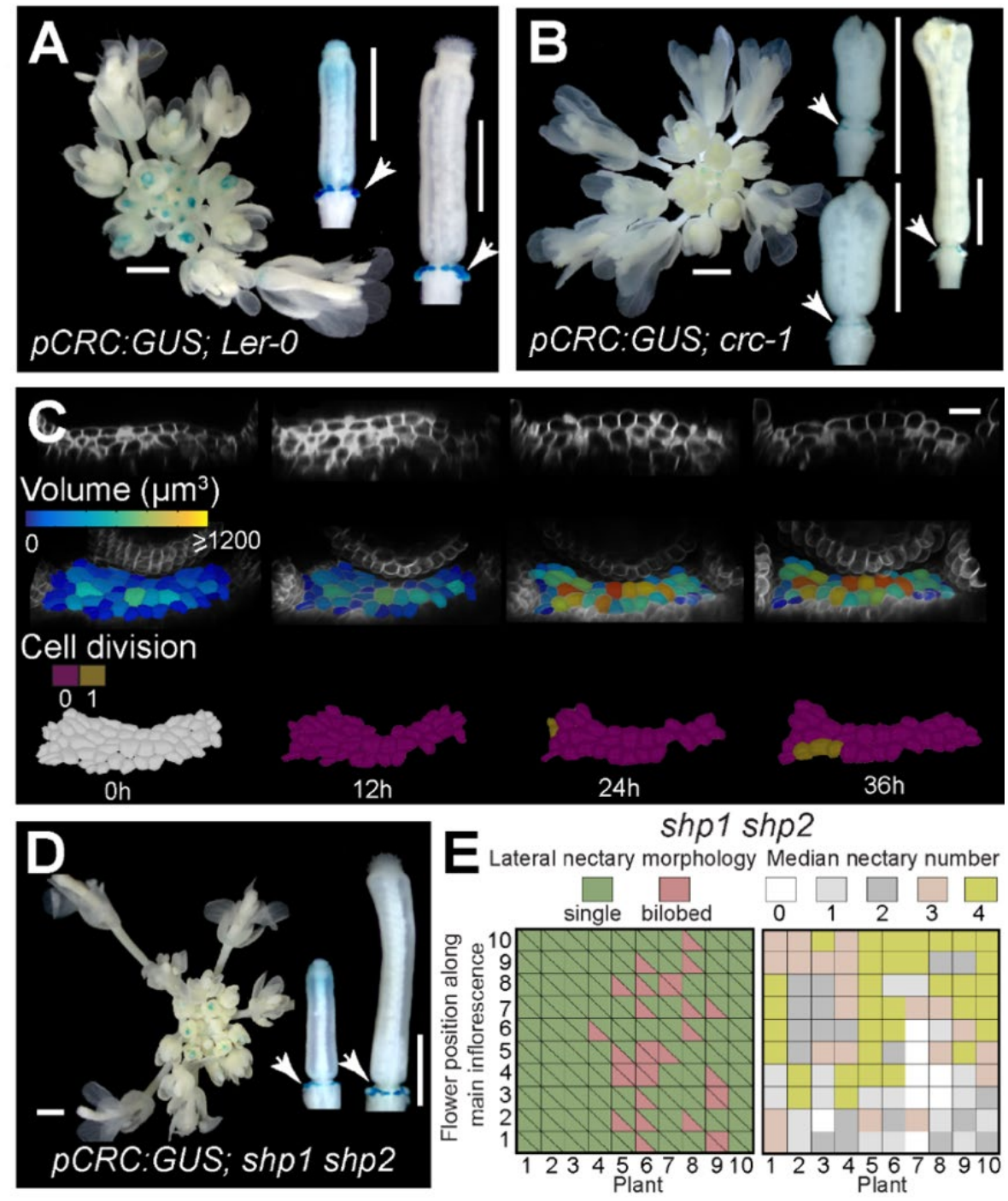
***CRC* promoter activity marks the nectary domain in *crc* and *shp1 shp2* mutants.** (A) CRC transcriptional reporter expression in wild-type flowers showing early carpel expression and persistent nectary expression throughout development. Dissected carpels (right) with arrows indicating nectaries. (B) CRC transcriptional reporter expression in *crc-1* mutant flowers. GUS signal is not detected in the carpel of the line shown, but a faint GUS signal is visible in the region where nectaries form in wild-type flowers. (C) Time-lapse confocal images of the floral base of developing *crc-2* flowers in the region where nectaries form in wild-type, showing very few cell divisions and no nectary outgrowth over 36 h. Top, digital cross-sections; middle, cell volume heatmaps; bottom, cell division heatmaps. (D) *CRC* transcriptional reporter expression in *shp1 shp2*. Left: inflorescence overview. Right: dissected carpels before anthesis and at anthesis, respectively. GUS signal is present in the carpel before anthesis and in the nectary domain, where it forms a continuous ring, as in wild type. (E) Nectary phenotypes scored in the first ten flowers of the main inflorescence. Each column represents an individual plant and each row a flower position, numbered from the first flower to open; 10 flowers were scored per plant in *shp1 shp2* (n = 100 flowers, 10 plants). First grid: lateral nectary morphology. Each rectangle is divided diagonally into two triangles representing the two lateral nectaries of a flower; cells of a single color indicate flowers in which both lateral nectaries were alike. Lateral nectaries were classified as single-lobed (green) and bilobed (pink). Second grid: number of median nectaries per flower. Scale bars: (A, B, D) 1 mm; (C) 20 µm.

These results point toward upstream factors that control *CRC* expression in the nectary domain. The C-lineage MADS-box genes (*AG*, *SHP1* and *SHP2*) have also been implicated in nectary development (Lee et al., 2005b; Morel et al., 2018). To evaluate the contribution of SHP1 and SHP2 to *CRC* expression, we introduced the *pCRC:GUS* reporter into the *shp1 shp2* double mutant, which is in the L*er*-0 background. Qualitatively, *pCRC:GUS* activity in the mutant formed a continuous ring, as in wild type (Figs 6A, 6D), indicating that *CRC* expression is active in the absence of functional SHP1 and SHP2, as shown previously (Morel et al., 2018), and the nectary domain formed normally. Nectary development in the double mutant was nonetheless affected. Although two lateral glands were invariably present in every flower (n = 100 flowers, 10 plants), the number of median glands was reduced and 66% of the mutant flowers formed fewer than four median nectaries (Fig. 6E), compared with 6.2% of L*er*-0 flowers, the matched wild-type background (Fig. S1A), indicating a contribution of *SHP1* and *SHP2* to median nectary formation.

## Discussion

Traditional imaging methods provide static snapshots of plant structure, masking continuous developmental transitions. By combining high-resolution live imaging with 3D cell tracking, we studied real-time growth dynamics in the nectary, a specialized organ that produces nectar (Roy et al., 2017). Growth measurements from plant organs have been largely confined to the surface (Vlad et al., 2014; Silveira et al., 2022; Burda et al., 2024; Gómez-Felipe et al., 2024), with notable 3D growth data of cell layers in the anther (Silveira et al., 2025). Here we extend such analysis to the nectary, following the inner tissue together with the epidermis of both median and lateral nectaries at cellular resolution.

*CRC* is required for nectary development, and *crc* mutants lack nectaries (Bowman and Smyth, 1999). Our high-resolution CRC protein accumulation data showed that the *Arabidopsis* nectary forms within a distinct ring-shaped domain, reminiscent of the whorls of the canonical floral organs (Coen and Meyerowitz, 1991). While prior *CRC* mRNA expression data (Bowman and Smyth, 1999) and scanning electron microscopy (Smyth et al., 1990; Davis, 1994) have been suggestive of a broader nectary domain extending beyond the lateral and median nectary outgrowths, our study provides a detailed spatiotemporal characterization of nectary domain establishment and elaboration *in vivo*. CRC accumulated in the nectary domain before the carpel, and in the medial region (late stage 5) before the lateral region (early stage 6); the two regions joined into a ring by stage 7. Outgrowth followed the opposite order: lateral nectaries emerged at stages 8–9 and median nectaries only at stages 11–12. The time at which CRC first accumulates therefore does not set the time of outgrowth, consistent with CRC being necessary but not sufficient for nectary formation (Bowman and Smyth, 1999; Baum et al., 2001).

Reporter analysis in the *crc* mutants separates the positioning of the nectary domain from its outgrowth. *pCRC:GUS* was active in the region corresponding to the nectary domain of *crc-1* flowers, which form no nectaries, so the positional information that delimits the domain reaches the *CRC* promoter without functional CRC protein. CRC is instead needed for the cell proliferation that turns this domain into a gland: in *crc-2*, cells in the corresponding region rarely divided and no outgrowth formed. Three limitations bound this interpretation. First, in the absence of independent early markers of nectary identity, we cannot tell whether the cells that activate the *CRC* promoter in *crc-1* have acquired nectary identity or merely occupy the position in which CRC would confer it; resolving this will require markers that act in parallel to CRC and no such markers are known. Second, staining in *crc-1* was faint and marked the nectary domain in only 10 of 36 independent lines. This could reflect positive feedback of CRC on its own expression or the absence of the proliferating cells that would normally carry the signal. Third, β-glucuronidase is a long-lived enzyme, so residual staining need not report ongoing transcription or active maintenance of the domain.

Among the upstream factors that could provide this positional input, the C-lineage MADS-box genes are the strongest candidates (Lee et al., 2005b; Morel et al., 2018). *CRC* expression is essentially unchanged in *shp1 shp2*, reduced approximately threefold in *ag*, and almost abolished in *ag shp1 shp2*, and nectaries are absent from the triple mutant (Morel et al., 2018), indicating that *CRC* is redundantly activated by the lineage as a whole rather than by any single member. Our data are consistent with this previous study: the *pCRC:GUS* ring formed normally in *shp1 shp2*. Yet 66% of the flowers scored had fewer than four median nectaries. *SHP1* and *SHP2* are thus dispensable for *CRC* activation but contribute to median nectary outgrowth, either through *CRC* levels that a qualitative reporter would not resolve or through other targets. The glands remaining in *shp1 shp2* are likely to depend on *AG* function. The median nectaries appear to be the most sensitive readout of this activity: they arise from the fewest founder cells, grow out last and vary in number even in the wild type. How the boundaries of the nectary ring domain are delimited remains an open question.

Following its establishment, the continuous ring is elaborated to produce typically six prominent protuberances: two larger lateral glands and four tapered median glands, which have been reported to be functionally distinct (Davis et al., 1998; Kram et al., 2009). The arrangement of these glands was invariant: every L*er*-0 and Col-0 flower formed two lateral nectaries, and median nectaries formed only at the bases of the long stamens. Gland shape and median nectary number were less constrained: most L*er*-0 lateral nectaries were single-lobed and most L*er*-0 flowers had four median nectaries, whereas in Col-0 42% of lateral nectaries were bilobed and 20% of flowers had fewer than four median nectaries (Fig. S1). Lateral nectary shape showed no trend with flower position along the inflorescence in either accession. The position of the nectary domain is therefore canalized, whereas its subdivision into glands varies from flower to flower at a frequency that depends on the genetic background (Penin and Logacheva, 2011; Hallgrimsson et al., 2019). Such variation, even between the two lateral nectaries of one flower, points to stochastic differences in local growth rather than to the position of the flower along the inflorescence.

How a continuous domain becomes discrete protuberances is a question of local cell behavior. Direct top-view live imaging of the entire nectary domain is precluded by its deep position within the flower and occlusion by the stamens. We therefore characterized domain elaboration separately in the lateral and medial planes, which give rise to the lateral and median nectaries, at cellular resolution. Both nectary types followed the same growth rules. The epidermis divided infrequently and only anticlinally, as expected for an L1-derived layer, and its cells enlarged four- to six-fold, the largest lying at the nectary base. The parenchyma divided more often and without a fixed orientation, so that cell number rose steeply (ten-fold in the median nectary) while cell volume only doubled. Fractional growth was higher in the parenchyma than in the epidermis at most intervals and never significantly lower. The two layers thus differ in cell enlargement and cell division. The nectary types differed in degree: the median nectary began with about one third as many cells and its epidermal and parenchyma divisions peaked in succession, whereas lateral epidermal divisions were steady.

Unlike many floral organs and the silique that rely heavily on anisotropic cell elongation for their final size (Ripoll et al., 2019; Silveira et al., 2022; Burda et al., 2024; Gómez-Felipe et al., 2024), the nectary remains a compact, raised structure in which we detected no zone of directional elongation, in which proliferation continues in the inner tissue while the epidermis enlarges over it, with the largest epidermal cells found at the nectary base. The enlargement of epidermal cells that rarely divide recalls the stipule, a lateral appendage at the base of the leaf in which cell differentiation is associated with endoreduplication under the control of the LATE MERISTEM IDENTITY1 (LMI1) homeodomain protein (Vuolo et al., 2018). Live imaging and volumetric growth analysis of the stipule showed that LMI1-dependent endoreduplication increases cell growth while curtailing proliferation, which limits organ size (Vuolo et al., 2018). The nectary epidermis shows a comparable combination of cell enlargement and infrequent division; whether a similar mechanism operates in the nectary remains unknown.

The concentration of cell divisions in the nectary parenchyma raises the question of which layer drives outgrowth. A recent 3D analysis of stamen development (Silveira et al., 2025) reconstructed growth of a single anther locule and showed that local growth patterns visible on the surface are largely driven by inner cell layers; our observations may represent another instance of this internal mechanical forcing, although we measured growth and not mechanical stress. A similar growth pattern is observed during lateral root initiation, where divisions in the pericycle drive outgrowth through the overlying layers (Vilches Barro et al., 2019). More frequent and more prolonged cell proliferation in the subepidermal mesophyll than in the epidermis has also been reported for the *Arabidopsis* leaf (Fox et al., 2018). Subtle differences in growth dynamics between the lateral and median nectaries likely underlie their distinct final shapes: the median nectaries are narrower and more tapered, while the lateral nectaries are broader and larger. Differences in local growth rate and growth anisotropy likewise distinguish leaf from floral primordia, which begin as similar outgrowths (Peng et al., 2022). This may partly reflect their spatial context, where the lateral nectaries associated with the filament base of a single lateral stamen have more space to expand, whereas median nectaries may be constrained by crowding from the filament bases of the medial stamens. Comparable constraints shape lateral root primordia, whose final geometry depends on the mechanical properties of the overlying tissue (Lucas et al., 2013) and requires active accommodation by the neighboring endodermal cells they displace (Vermeer et al., 2014); whether the stamen filament bases impose an equivalent constraint on median nectary shape is unclear.

Nectary morphogenesis is not only a matter of outgrowth: the gland also acquires its own epidermal identity, of which the nectarostomata are a clear example. Nectarostomata differ from conventional stomata in that they are continuously open, suggesting that they lack environmental control. Nectarostomata also form next to one another: GMCs marked by MUTE (Pillitteri et al., 2007; Adrian et al., 2015; Gong et al., 2023) were frequently adjacent to one another in the nectary, whereas in the sepal, anther and style of the same reporter line they were separated by at least one cell, as expected under the one-cell-spacing rule (Nadeau and Sack, 2002). Adjacent nectarostomata formed in both L*er*-0 and Col-0 and are therefore not a consequence of the *erecta* mutation carried by L*er*-0. Because adjacent stomata did not descend from the same meristemoid mother cell, the signals that normally keep neighboring stomatal lineages apart may be weakened or overridden in the nectary epidermis. The stomatal lineage itself appears conventional (Lau and Bergmann, 2012): in the four lineages in which the preceding division was captured, an asymmetric division was followed by the symmetric division of the GMC. Nectarostomata sharing a cell wall form small clusters that may be advantageous where nectar is released from a small, compact gland. Although we did not quantify this, more nectarostomata per gland appeared to form in Col-0 than in L*er*-0, consistent with Col-0 ranking among accessions with higher stomatal density surveyed (Rath et al., 2026) and the role of *ERECTA* in stomatal lineage and floral organ patterning (Passardi et al., 2007; van Zanten et al., 2009).

How far these findings extend beyond *Arabidopsis* remains to be established. The association between *CRC* and nectary development is widespread: *CRC* expression in developing nectaries has been documented across the core eudicots and appears to have been recruited to this role within the clade (Lee et al., 2005a). It is not, however, a universal requirement: nectary development in *Penstemon barbatus* proceeds independently of *CRC* (Katzer et al., 2025), indicating that the regulatory route to a nectary is itself variable among eudicots. Regulators other than CRC, including STYLISH and AP2-type transcription factors, are required for nectary formation in other lineages (reviewed in Liao et al., 2025). Nectaries also differ widely in position, number and tissue of origin, and receptacular, staminal and septal nectaries are not structurally equivalent (Bernardello, 2007; Liao et al., 2025). The cellular behaviors described here therefore apply most directly to receptacular nectaries in *Arabidopsis* and other Brassicaceae species and should be treated as hypotheses for nectaries of different developmental origin.

Together, our morphological and molecular analyses reveal that the nectary is established within a ring-shaped domain that is differentially elaborated along the lateral and medial floral axes, and that positioning of the domain and its outgrowth are genetically separable. We further identify epidermal cell enlargement and parenchyma proliferation as layer-specific growth modules shared by the lateral and median nectaries. By capturing the internal and external cellular growth dynamics of the developing nectary, this study provides a baseline for analyzing mutants with altered nectary size or shape, such as *bop1 bop2* and *arf6 arf8* (Kram et al., 2009; Reeves et al., 2012), and for dissecting the molecular and cellular networks that coordinate nectary development.

## Limitations of the study

Several limitations of the growth analysis should be kept in mind. The time-lapse series began once the incipient nectary could be exposed in stage 8 buds, so founder cells are defined retrospectively by lineage, without a marker of nectary identity, and earlier events were not captured. The analysis rests on three nectaries of each type; beyond 48 h, the innermost cells of the lateral nectary could not be segmented, so its cell numbers at 60 and 72 h are minimum estimates. The imaging depth also did not reach the vascular traces that supply the nectary, so vascular connections to the gland were not examined. The division that precedes GMC formation was resolved in only four stomatal lineages; following the lineage from its first division will require imaging at shorter intervals and early stomatal-lineage markers. Finally, growth was quantified in L*er*-0, which carries the *erecta* mutation (Passardi et al., 2007; van Zanten et al., 2009); gland arrangement and adjacent nectarostomata were confirmed in Col-0, but growth dynamics were not.

## Acknowledgements

We thank Barry Stein and Andras Kun at the Indiana University LMIC and EMC Facilities for confocal and electron microscopy support. We thank Sid Shaw, Roger Innes, Craig Pikaard, Charles Davis, Elena Kramer and members of the Nikolov Lab for critically reading the manuscript. We are grateful to Dominique Bergmann for sharing MUTE reporter seeds. JAL acknowledges support from NIH R01GM120623-04. DK acknowledges support from Discovery grant (RGPIN-2025-04418), Alliance International Catalyst grant (ALLRP 571368-2021) from the Natural Sciences and Engineering Research Council of Canada, and an Instrument Grant 37805 by Canada Foundation for Innovation. This work was supported by startup funds from the University of California, Los Angeles and Indiana University to LAN.

## Author contributions

AGF and LAN designed the experiments and wrote the manuscript. AGF performed the live imaging experiments, 3D segmentation, laser confocal image acquisition and data analysis. KW and AJ assisted with 3D segmentation. MK and JAL generated the recombineered CRC clone. DK advised on the live imaging experiments and supported pilot experiments. AGF and LAN prepared the figures. All authors edited and approved the manuscript.

## Data access

Indiana University, DataCORE, https://doi.org/10.5967/zjgq-vp66

## AI Statement

AI tools (Claude) were used to improve human-generated texts for readability and style

## Materials and methods

### Plant materials and growth conditions

*Arabidopsis thaliana* accession Landsberg *erecta* (L*er*-0) was used as the wild-type experimental model and as the genetic background for all generated transgenic lines. L*er*-0 carries the *erecta* mutation, which causes distinctive developmental phenotypes (Passardi et al., 2007; van Zanten et al., 2009). Columbia-0 (Col-0) was used to compare nectary morphology and nectarostomata. Flowering plants were grown on soil in growth chambers under long-day conditions (21°C, 16 h light at 100 µmol m⁻² s⁻¹ / 19°C, 8 h dark). Seeds of *crabs claw-1* (*crc-1*, ABRC stock CS3814) and *crabs claw-2* (*crc-2*, ABRC stock CS3815), both in the L*er*-0 background, and *shatterproof1-1 shatterproof2-1* (*shp1-1 shp2-1*, ABRC stock CS3843; in the L*er*-0 background) were obtained from the Arabidopsis Biological Resource Center (ABRC). Homozygosity of *crc* mutants was confirmed by segregation analysis and phenotyping. Plants homozygous for the *shp1-1* and/or *shp2-1* alleles were identified by PCR genotyping using oligonucleotides described by Liljegren et al. (2000). Amplification with the oligo (5′-GTGACGGAAGGAGGGTTGACG-3′) and a T-DNA-specific oligo (5′-GATGCACTCGAAATCAGCCAATTTTAGAC-3′) yields a 597-base pair (bp) product in plants containing the *shp1-1* allele; amplification using the oligos 5′-GTGACGGAAGGAGGGTTGACG-3′ and 5′-GTCTACTGATGAGTTGTCACTAGG-3′ yields an 871-bp product in plants with a wild-type allele of *SHP1*, and no product in plants homozygous for the *shp1-1* allele. Amplification using the oligos 5′-GAGGATAGAGAACACTACGAATCGTC-3′ and 5′-CAGGTCAAGTCAATAGATTCCCTAC-3′ yields a 1.5-kb product in plants with a wild-type allele of *SHP2*, and a single 2.8-kb product in plants homozygous for the *shp2-1* allele. The plasma membrane marker *pUBQ10:myr-YFP* (Willis et al., 2016) was introduced into L*er*-0 and *crc-2* by floral dip. Seeds of MUTEp:MUTE-YFP (Col-0 background) were kindly provided by the Bergmann laboratory (Adrian et al., 2015).

### Scanning electron microscopy

Plant material was fixed overnight in formalin-acetic acid-alcohol (FAA; water:ethanol:acetic acid:formalin = 20:18:1:1, v/v/v/v), then dehydrated through a graded ethanol series (50%, 70%, 80%, 90%, 95%, and 2x 100% [v/v]). Dehydrated samples were critical-point dried using a Samdri-PVT-3D (Tousimis Research, Rockville, MD, USA), mounted on aluminum stubs, and sputter-coated with Pd/Pt (20 mA, 180 s) or Pt/Au (40 mA, 180 s). Samples were imaged using an EVO-SEM at 10.0 keV.

### Lateral and median nectaries quantification

L*er*-0, Col-0 and *shp1 shp2* flowers were dissected at anthesis and scored under a Zeiss Stemi 508 stereomicroscope. Every flower of the main inflorescence was scored in sequence and numbered by position from the first flower to open, following the phyllotactic sequence: up to 40 flowers per plant in L*er*-0 (7 plants), 20 per plant in Col-0 (5 plants) and the first 10 flowers per plant in *shp1 shp2* (10 plants). A structure was counted as a nectary only when it formed a distinct protrusion that was fully visible in the dissected flower. For median nectaries, the number of visible tapered protrusions was counted per flower; small bulges of the receptacle that did not form a distinct tapered outgrowth were not counted. Lateral nectaries were scored for morphology as single-lobed, emarginate (a shallow apical notch), bifid (divided into two parts at the tip, without separation at the base) or bilobed (two separate lobes).

### BAC recombineering of CRC translational reporter (CRC::2xYPet)

A *CRC*::2×YPet::3×FLAG C-terminal fusion was generated by two-step recombineering with *galK* selection and 2-deoxy-galactose counterselection as described in Warming et al. (2005). *E. coli* SW102 cells were transformed with the transformation-competent BAC K16N08 (Hirose et al., 2015). The *galK* and 2×YPet-3×FLAG cassettes with *CRC* homology arms were amplified using the primers 5’-AGA TTT AAA ATG TTT TGT TCA ATT AGG GCT TGG GAT TCG GTG AGA AGA AGG GTT CGA AAT CGA TAA GC-3’ (forward) and 5’-ACA CGT GCA TGC GTT TGT TAT TTT TAG GCT TCT TTT CCC CTG AGT TTT GTA TCT CAT TAA AGC AGG ACT CT-3’ (reverse). Successful recombination events were screened using 5’-GCCACAACATGATCCATGTAAGC-3’ (forward) and 5’-CACAGAAGAACAACACAAGATGAG-3’ (reverse). The correct BAC clone was transformed into *crc-2*, transformants selected on hygromycin, and transgenic plants with successfully complemented mutant phenotype were used for imaging.

### Confocal microscopy and image acquisition

Lateral nectary live imaging was performed on a Zeiss LSM 800 upright confocal laser scanning microscope equipped with a long-working-distance water-immersion objective (W Plan-Apochromat 40×/1.0 DIC VIS-IRM27). YPet and YFP were excited using a 488 nm diode laser and emission collected from 490–520 nm. Confocal stacks were acquired at 0.5–1 µm z-steps, 16-bit image depth, and 512 × 512 pixel resolution. Median nectary live imaging was performed on a Leica Stellaris 8 FALCON equipped with a water-immersion objective (HC PL Apo CS2 lambda blue 40×/1.1, WD 0.65 mm) and an invertoscope attachment (Nimchuk and Perdue, 2017). CRC::2xYPet reporter imaging was performed on the same Leica Stellaris 8 FALCON with the invertoscope attachment, using a long-working-distance water-immersion objective (HC FLUOTAR L 25×/0.95 W VISIR, WD 2.4 mm), with FM4-64 as counterstain.

### Live-imaging microscopy

Inflorescences from three-week-old plants were cut 2 cm below the apex, and the oldest floral buds were removed with fine tweezers to expose younger floral primordia. Sepals of stage 8 flowers (Smyth et al., 1990) were manually removed with a needle and fine tweezers to expose the incipient lateral or median nectary. In *crc-2*, which forms no nectaries, the corresponding region was identified by its position in flowers staged in the same way and matched to the wild-type series. Dissected inflorescences were transferred to 60 mm Petri dishes containing half-strength Murashige and Skoog (MS) medium with vitamins (Murashige and Skoog, 1962), supplemented with 1.5% agar (w/v), 1% sucrose (w/v), and 0.1% Plant Preservative Mixture (PPM™, Plant Cell Technology; v/v). Inflorescences were placed horizontally in a cavity cut into the culture medium (Silveira et al., 2022; Wang et al., 2025) and immersed in water to allow imaging of the floral base near the base of the filaments. Confocal stacks were collected every 12 h for up to five days; the first 72 h (seven time points) were analyzed. Between imaging sessions, water was removed and samples were transferred to a growth chamber under standard long-day conditions (16 h light at 95 µmol m⁻² s⁻¹, 50–60% relative humidity, 22 ± 1°C).

### Image analysis and quantification

Images were processed and analyzed using MorphoGraphX software (Barbier de Reuille et al., 2015; Strauss et al., 2022). The 3D segmentation pipeline followed the methods described in Silveira *et al*. (2025), with the following adaptations: 3D segmentation was performed using the CNN tool in MorphoGraphX, following the workflow described in the tutorial available on the Richard Smith YouTube channel (https://www.youtube.com/@richardsmithlab6238). The CNN tool helps define the cell contours from the confocal stacks: stacks/Gaussian Blur stack/CNN/UNet3D Prediction/BasselCombinedUNet.pt. For volumetric growth tracking, 3D stacks were segmented using the ‘ITK Watershed Auto Seeded’ tool with a threshold between 500 and 1,200 depending on the quality of confocal signal. Incorrectly segmented cells were manually corrected by fusing all labels belonging to one cell. Corrected cell volumes were used to create 3D meshes using the ‘Marching Cubes 3D’ tool with 1 µm cube size. Parent–daughter relationships between consecutive time points were assigned manually using the Grab Label from Other Surface and Pick Label in Mesh 1 and Fill Parent in Mesh 2 tools. Cell lineages across multiple time points were computed using a custom Python script that combined parent–daughter relationships between consecutive time points. Cell volume and surface area increases were quantified as the relative change between the volume or area of a mother cell and the summed volume or area of its daughter cell(s) at the subsequent time point, expressed as a percentage. Cell proliferation was quantified by tracking individual cells over time and counting the number of daughter cells produced per mother cell between consecutive time points. Median nectaries were segmented in full (100% of gland volume) in two of the three time-lapse series at every time point; no nectary parenchyma cells were recovered from the first two time points in one of the replicates. For lateral nectaries, segmentation was 100% complete up to 48 h; thereafter, signal attenuation at depth prevented reliable detection of cell boundaries in the innermost tissue and the epidermis facing the lateral stamen. Segmentation covered approximately 80% of gland volume at 60 h in all three samples, and 40% at 72 h in samples 1 and 2 (epidermis and parenchyma cells) and only part of the nectary epidermis in sample 3. Cell counts and volumes reported for the lateral nectary at 60 and 72 h therefore refer only to the segmented region and do not reflect the lateral gland in its entirety.

### Statistical analysis

Statistical analyses were performed in R (R Core Team, 2025) using data from three independent biological replicates. The distributions of cell volume, surface area, fractional volume increase, and fractional area expansion across seven time points (0–72 h) were visualized as violin plots showing the 5th–95th percentile range, with data from all three replicates pooled. Differences between the nectary epidermis and parenchyma at each time interval were assessed using the Wilcoxon rank-sum test, with p-values adjusted for multiple comparisons using the Benjamini–Hochberg correction. Cell numbers were quantified separately for the epidermis and parenchyma of each nectary at each time point from three-dimensional segmentations. Each nectary was treated as an independent biological replicate (n = 3 per time point and layer, except where segmentation was incomplete). The effects of developmental time and cell layer on cell number were assessed by two-way analysis of variance with time point and cell layer as fixed factors and their interaction. The time × layer interaction was taken as the primary statistic, since it tests whether the two layers differ in the way cell number changes across the time course. Sums of squares were computed by model comparison (Type II), with unequal group sizes accommodated by weighting, and F statistics were evaluated against the pooled within-group mean square. Data are presented as mean ± SD, and p < 0.05 was considered significant.

### Transcriptional reporter

To generate a *CRC* transcriptional reporter (*pCRC:GUS*), a 4,081 bp fragment upstream of the *CRC* start codon was amplified with PrimeSTAR GXL DNA polymerase (Takara) using primers LN81 (5’-GAGActgcagTGGCAGTTTTAAAATCCCTTTGT-3’) and LN82 (5’-GAGAcccgggGGTCTTTAGCGAATGGATTGAAA-3’), digested with PstI and XmaI (NEB), and ligated into the pBJ36 intermediate vector upstream of the *GUS* reporter using T4 Ligase (NEB). Correct clones were confirmed by restriction digest and Sanger sequencing. A NotI fragment carrying the *pCRC:GUS* fusion was ligated into a similarly digested pMLBART binary vector, which confers spectinomycin resistance in bacteria and glufosinate resistance in plants. The binary vector was introduced into *Agrobacterium tumefaciens* GV3101 by electroporation, and transgenic plants in the L*er*-0 and *shp1 shp2* double mutant background, and in *crc-1*, were generated by floral dip. T1 plants were selected on soil by spraying with 1:2,000 BASTA solution (Bayer). Independent T1 lines were assessed by GUS staining for staining patterns and signal intensity (20 lines in L*er*-0 and 36 in *crc-1*).

### GUS histochemistry

Inflorescences were fixed in ice-cold acetone at −20°C for at least 30 minutes, washed twice with distilled water, and incubated in GUS staining solution (2 mM X-Gluc, 2 mM ferrocyanide, 2 mM ferricyanide, 100 mM EDTA, and 0.2% Triton X-100 in 100 mM phosphate buffer) at 37°C for 45 minutes. Stained inflorescences were washed twice with distilled water and stored in 70% ethanol for several days to remove residual chlorophyll. Images were acquired using a Stemi 508 stereomicroscope with an Axiocam 208 camera (Carl Zeiss).

## Supplementary Figures

Fig. S1. Lateral and median nectary phenotypes along the main inflorescence of Arabidopsis Ler-0 and Col-0 accessions.

Fig. S2. Additional biological replicates for time-lapse growth analyses of median and lateral nectaries.

Fig. S3. Fractional cell volume increase in lateral and median nectaries during development.

Fig. S4. Cell area and fractional area expansion in the lateral nectary.

Fig. S5. Cell area and fractional area expansion in the median nectary.

Fig. S6. Orientation of cell divisions in lateral and median nectaries during development.

Fig. S7. CRC accumulation in the carpel during flower development.

## References

1. Adrian, J., Chang, J., Ballenger, C. E., Bargmann, B. O. R., Alassimone, J., Davies, K. A., Lau, O. S., Matos, J. L., Hachez, C., Lanctot, A., et al. (2015). Transcriptome Dynamics of the Stomatal Lineage: Birth, Amplification, and Termination of a Self-Renewing Population. Developmental Cell 33, 107–118.

2. Alvarez, J. and Smyth, D. R. (1999). CRABS CLAW and SPATULA, two Arabidopsis genes that control carpel development in parallel with AGAMOUS. Development 126, 2377–2386.

3. Barbier de Reuille, P., Routier-Kierzkowska, A.-L., Kierzkowski, D., Bassel, G. W., Schüpbach, T., Tauriello, G., Bajpai, N., Strauss, S., Weber, A., Kiss, A., et al. (2015). MorphoGraphX: A platform for quantifying morphogenesis in 4D. eLife 4, e05864.

4. Baum, S. F., Eshed, Y. and Bowman, J. L. (2001). The Arabidopsis nectary is an ABC-independent floral structure. Development 128, 4657–4667.

5. Bernardello, G. (2007). A systematic survey of floral nectaries. In Nectaries and Nectar (ed. S. W. Nicolson, M. Nepi and E. Pacini), pp. 19–128. Dordrecht: Springer Netherlands.

6. Bowman, J. L. and Smyth, D. R. (1999). CRABS CLAW, a gene that regulates carpel and nectary development in Arabidopsis, encodes a novel protein with zinc finger and helix-loop-helix domains. Development 126, 2387–2396.

7. Burda, I., Brauns, F., Clark, F. K., Li, C.-B. and Roeder, A. H. K. (2024). Robust organ size in Arabidopsis is primarily governed by cell growth rather than cell division patterns. Development 151, dev202531.

8. Carey, S., Zenchyzen, B., Deneka, A. J. and Hall, J. C. (2023). Nectary development in Cleome violacea. Front. Plant Sci. 13, 1085900.

9. Coen, E. S. and Meyerowitz, E. M. (1991). The war of the whorls: genetic interactions controlling flower development. Nature 353, 31–37.

10. Davis, A. R., Pylatuik, J. D., Paradis, J. C. and Low, N. H. (1998). Nectar-carbohydrate production and composition vary in relation to nectary anatomy and location within individual flowers of several species of Brassicaceae. Planta 205, 305–318.

11. Davis, A. R. (1994). Wild-type nectary morphology and development. In Arabidopsis: An atlas of morphology and development (ed. J. Bowman), pp 172–177. New York: *Springer-Verlag*.

12. Fox, S., Southam, P., Pantin, F., Kennaway, R., Robinson, S., Castorina, G., Sánchez-Corrales, Y. E., Sablowski, R., Chan, J., Grieneisen, V., et al. (2018). Spatiotemporal coordination of cell division and growth during organ morphogenesis. PLoS Biol. 16, e2005952.

13. Gómez-Felipe, A., Branchini, E., Wang, B., Marconi, M., Bertrand-Rakusová, H., Stan, T., Burkiewicz, J., de Folter, S., Routier-Kierzkowska, A.-L., Wabnik, K., et al. (2024). Two orthogonal differentiation gradients locally coordinate fruit morphogenesis. Nat Commun 15, 2912.

14. Gong, Y., Dale, R., Fung, H. F., Amador, G. O., Smit, M. E. and Bergmann, D. C. (2023). A cell size threshold triggers commitment to stomatal fate in *Arabidopsis*. Sci. Adv. 9, eadf3497.

15. Hallgrimsson, B., Green, R. M., Katz, D. C., Fish, J. L., Bernier, F. P., Roseman, C. C., Young, N. M., Cheverud, J. M. and Marcucio, R. S. (2019). The developmental-genetics of canalization. Semin Cell Dev Biol 88, 67–79.

16. Hirose, Y., Suda, K., Liu, Y.-G., Sato, S., Nakamura, Y., Yokoyama, K., Yamamoto, N., Hanano, S., Takita, E., Sakurai, N., et al. (2015). The Arabidopsis TAC Position Viewer: a high-resolution map of transformation-competent artificial chromosome (TAC) clones aligned with the Arabidopsis thaliana Columbia-0 genome. Plant J 83, 1114–1122.

17. Katzer, A. M., Wessinger, C. A., Anaya, B. M. and Hileman, L. C. (2025). *CRABS CLAW*-independent floral nectary development in *Penstemon barbatus*. American Journal of Botany 112, e70058.

18. Kram, B. W., Xu, W. W. and Carter, C. J. (2009). Uncovering the Arabidopsis thaliana nectary transcriptome: investigation of differential gene expression in floral nectariferous tissues. BMC Plant Biol 9, 92.

19. Lau, O. S. and Bergmann, D. C. (2012). Stomatal development: a plant’s perspective on cell polarity, cell fate transitions and intercellular communication. Development 139, 3683–3692.

20. Lee, J.-Y., Baum, S. F., Oh, S.-H., Jiang, C.-Z., Chen, J.-C. and Bowman, J. L. (2005a). Recruitment of CRABS CLAW to promote nectary development within the eudicot clade. Development 132, 5021–5032.

21. Lee, J.-Y., Baum, S. F., Alvarez, J., Patel, A., Chitwood, D. H. and Bowman, J. L. (2005b). Activation of CRABS CLAW in the nectaries and carpels of Arabidopsis. Plant Cell 17, 25–36.

22. Liao, I. T., Gong, Y., Kramer, E. M. and Nikolov, L. A. (2025). The developmental basis of floral nectary diversity and evolution. New Phytologist 246, 2462–2477.

23. Liljegren, S. J., Ditta, G. S., Eshed, Y., Savidge, B., Bowman, J. L. and Yanofsky, M. F. (2000). SHATTERPROOF MADS-box genes control seed dispersal in Arabidopsis. Nature 404, 766–770.

24. Lin, I. W., Sosso, D., Chen, L.-Q., Gase, K., Kim, S.-G., Kessler, D., Klinkenberg, P. M., Gorder, M. K., Hou, B.-H., Qu, X.-Q., et al. (2014). Nectar secretion requires sucrose phosphate synthases and the sugar transporter SWEET9. Nature 508, 546–549.

25. Lucas, M., Kenobi, K., Von Wangenheim, D., Voβ, U., Swarup, K., De Smet, I., Van Damme, D., Lawrence, T., Péret, B., Moscardi, E., et al. (2013). Lateral root morphogenesis is dependent on the mechanical properties of the overlaying tissues. Proc. Natl. Acad. Sci. U.S.A. 110, 5229–5234.

26. Morel, P., Heijmans, K., Ament, L., Chopy, M., Trehin, C., Chambrier, P., Bento, S. R., Bimbo, A., and Vandenbussche, M. (2018). The floral C-lineage genes trigger nectary development in Petunia and Arabidopsis. Plant Cell 30, 2020–2037.

27. Murashige, T. and Skoog, F. (1962). A Revised Medium for Rapid Growth and Bio Assays with Tobacco Tissue Cultures. Physiologia Plantarum 15, 473–497.

28. Nadeau, J. A. and Sack, F. D. (2002). Control of Stomatal Distribution on the Arabidopsis Leaf Surface. Science 296, 1697–1700.

29. Nicolson, S. W., Nepi, M. and Pacini, E. eds. (2007). Nectaries and Nectar. Dordrecht: Springer Netherlands.

30. Nimchuk, Z. L. and Perdue, T. D. (2017). Live Imaging of Shoot Meristems on an Inverted Confocal Microscope Using an Objective Lens Inverter Attachment. Front. Plant Sci. 8,773.

31. Orashakova, S., Lange, M., Lange, S., Wege, S. and Becker, A. (2009). The CRABS CLAW ortholog from California poppy (Eschscholzia californica, Papaveraceae), EcCRC, is involved in floral meristem termination, gynoecium differentiation and ovule initiation. The Plant Journal 58, 682–693.

32. Passardi, F., Dobias, J., Valério, L., Guimil, S., Penel, C. and Dunand, C. (2007). Morphological and physiological traits of three major Arabidopsis thaliana accessions. Journal of Plant Physiology 164, 980–992.

33. Peng, Z., Alique, D., Xiong, Y., Hu, J., Cao, X., Lü, S., Long, M., Wang, Y., Wabnik, K. and Jiao, Y. (2022). Differential growth dynamics control aerial organ geometry. Current Biology 32, 4854–4868.e5.

34. Penin, A. A. and Logacheva, M. D. (2011). Correlation between number and position of floral organs in Arabidopsis. Ann Bot 108, 123–131.

35. Pillitteri, L. J., Sloan, D. B., Bogenschutz, N. L. and Torii, K. U. (2007). Termination of asymmetric cell division and differentiation of stomata. Nature 445, 501–505.

36. R Core Team (2025). R: A Language and Environment for Statistical Computing. Vienna, Austria: R Foundation for Statistical Computing.

37. Rath, M., Sharma, N., Mani, M. and Bergmann, D. C. (2026). Stomatal setpoints and environmental responsiveness are sculpted by developmental trajectories. Current Biology 36, 2759–2771.e4.

38. Reeves, P. H., Ellis, C. M., Ploense, S. E., Wu, M.-F., Yadav, V., Tholl, D., Chételat, A., Haupt, I., Kennerley, B. J., Hodgens, C., et al. (2012). A regulatory network for coordinated flower maturation. PLoS Genet. 8, e1002506.

39. Ripoll, J-J., Zhu, M., Brocke, S., Hon, C. T., Yanofsky, M. F., Boudaoud, A., and Roeder, A. H. K. (2019). Growth dynamics of the Arabidopsis fruit is mediated by cell expansion. Proc Natl Acad Sci U S A 116, 25333–25342.

40. Roy, R., Schmitt, A. J., Thomas, J. B. and Carter, C. J. (2017). Review: Nectar biology: From molecules to ecosystems. Plant Science 262, 148–164.

41. Silveira, S. R., Le Gloanec, C., Gómez-Felipe, A., Routier-Kierzkowska, A.-L. and Kierzkowski, D. (2022). Live-imaging provides an atlas of cellular growth dynamics in the stamen. Plant Physiol 188, 769–781.

42. Silveira, S. R., Collet, L., Haque, S. M., Lapierre, L., Bagniewska-Zadworna, A., Smith, R. S., Gosselin, F. P., Routier-Kierzkowska, A.-L. and Kierzkowski, D. (2025). Mechanical interactions between tissue layers underlie plant morphogenesis. Nat. Plants 11, 909–923.

43. Smyth, D. R., Bowman, J. L. and Meyerowitz, E. M. (1990). Early flower development in Arabidopsis. Plant Cell 2, 755–767.

44. Strauss, S., Runions, A., Lane, B., Eschweiler, D., Bajpai, N., Trozzi, N., Routier-Kierzkowska, A.-L., Yoshida, S., Rodrigues da Silveira, S., Vijayan, A., et al. (2022). Using positional information to provide context for biological image analysis with MorphoGraphX 2.0. eLife 11, e72601.

45. Tan, F.-Q., Slavkovic, F., Zhang, M., Adam, G., Troadec, C., Jiang, Z.-H., Verdenaud, M., Shirazi Parsa, H., Cuzzi, D., Liu, X., et al. (2026). Genetic coupling of floral rewards and signals underlies pollinator attraction. Cell S009286742601216X.

46. Van Zanten, M., Snoek, L. B., Proveniers, M. C. G. and Peeters, A. J. M. (2009). The many functions of ERECTA. Trends in Plant Science 14, 214–218.

47. Vermeer, J. E. M., Von Wangenheim, D., Barberon, M., Lee, Y., Stelzer, E. H. K., Maizel, A. and Geldner, N. (2014). A Spatial Accommodation by Neighboring Cells Is Required for Organ Initiation in *Arabidopsis*. Science 343, 178–183.

48. Vilches Barro, A., Stöckle, D., Thellmann, M., Ruiz-Duarte, P., Bald, L., Louveaux, M., Von Born, P., Denninger, P., Goh, T., Fukaki, H., et al. (2019). Cytoskeleton Dynamics Are Necessary for Early Events of Lateral Root Initiation in Arabidopsis. Current Biology 29, 2443–2454.e5.

49. Vlad, D., Kierzkowski, D., Rast, M. I., Vuolo, F., Dello Ioio, R., Galinha, C., Gan, X., Hajheidari, M., Hay, A., Smith, R. S., Huijser, P., Bailey, C. D., and Tsiantis, M. (2014). Leaf shape evolution through duplication, regulatory diversification, and loss of a homeobox gene. Science 343, 780–783.

50. Vuolo, F., Kierzkowski, D., Runions, A., Hajheidari, M., Mentink, R. A., Das Gupta, M., Zhang, Z., Vlad, D., Wang, Y., Pecinka, A., et al. (2018). LMI1 homeodomain protein regulates organ proportions by spatial modulation of endoreduplication. Genes Dev. 32, 1361–1366.

51. Wang, B., Bauer, A., Gómez-Felipe, A., Silveira, S. and Kierzkowski, D. (2025). Confocal Live Imaging of Reproductive Organs Development in Arabidopsis. BIO-PROTOCOL 15, e5177.

52. Warming, S., Costantino, N., Court, D. L., Jenkins, N. A. and Copeland, N. G. (2005). Simple and highly efficient BAC recombineering using galK selection. Nucleic Acids Res 33, e36.

53. Willis, L., Refahi, Y., Wightman, R., Landrein, B., Teles, J., Huang, K. C., Meyerowitz, E. M. and Jönsson, H. (2016). Cell size and growth regulation in the Arabidopsis thaliana apical stem cell niche. Proc Natl Acad Sci U S A 113, E8238–E8246.

