## Supplementary Figures for "Common growth rules shape the lateral and median nectaries of *Arabidopsis*"

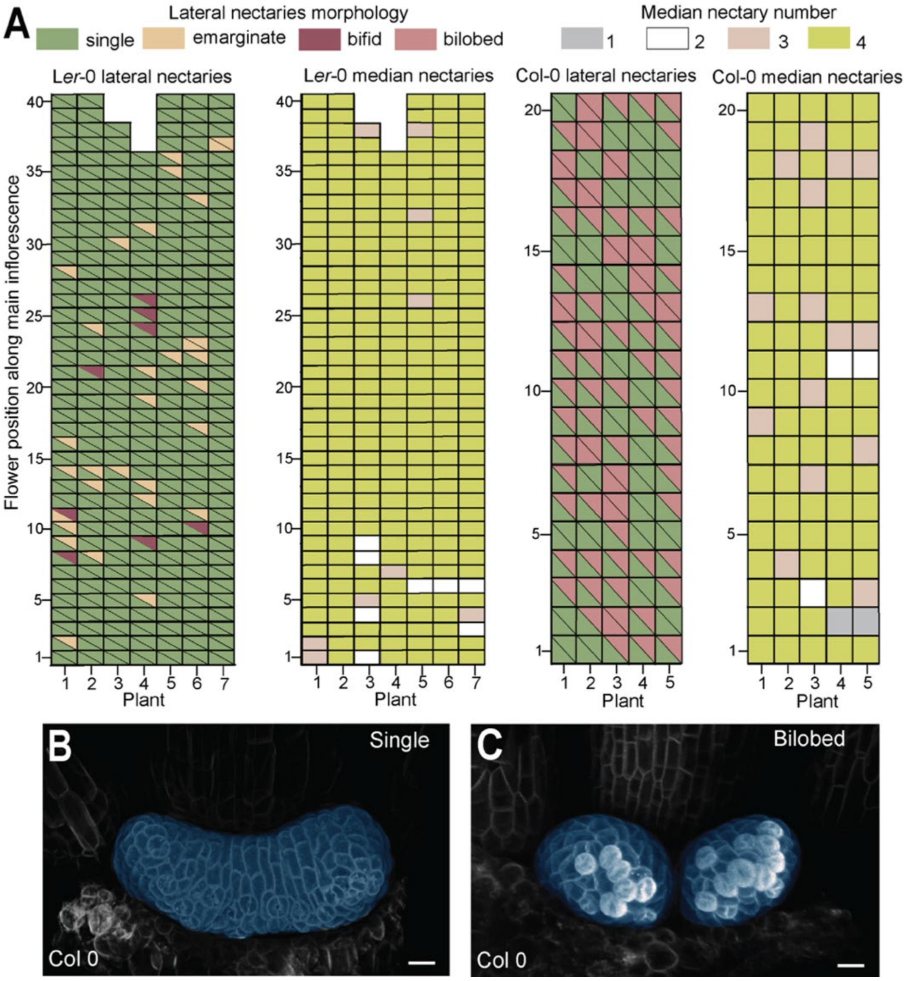


**Fig. S1. Lateral and median nectary phenotypes along the main inflorescence of *Arabidopsis* L*er*-0 and Col-0 accessions**. **(A)** Nectary phenotypes scored in every flower of the main inflorescence. Each column represents an individual plant and each row a flower position, numbered from the first flower to open up to 40 flowers scored per plant in L*er*-0 (274 flowers from 7 plants) and 20 per plant in Col-0 (100 flowers from 5 plants). First and third grids: lateral nectary morphology. Each rectangle is divided diagonally into two triangles representing the two lateral nectaries of a flower; cells of a single color therefore indicate flowers in which both lateral nectaries were alike. Lateral nectaries were classified as single-lobed, emarginate (a shallow apical notch), bifid (divided into two parts at the tip, without separation at the base) or bilobed (two separate lobes). Second and fourth grids: number of median nectaries per flower. Color keys above apply to all four grids. Empty cells at the top of the L*er*-0 grids are positions at which no flower was scored (plants 3 and 4 bore 38 and 36 flowers). (B, C) Confocal maximal projections of Col-0 lateral nectaries showing the two predominant morphologies: a single lobe (B) and bilobed (C). Nectarostomata in direct contact with one another are visible on the gland surface (C). Nectary tissue is shaded blue; surrounding floral tissue is shown in grey. Scale bars: 20 μm.

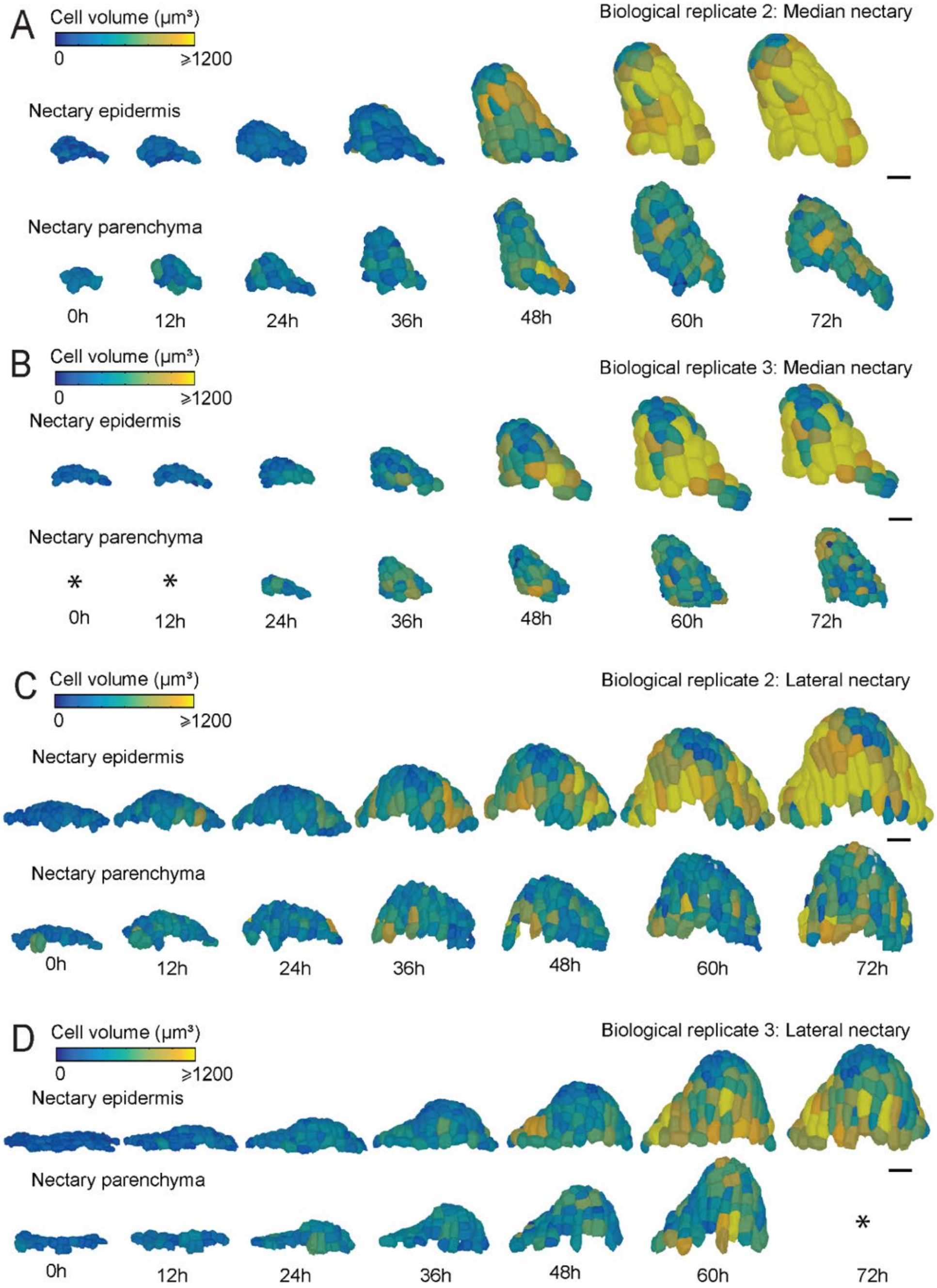


**Fig. S2. Additional biological replicates for time-lapse growth analyses of median and lateral nectaries.** Replicate 1 is the one shown in Figs 2 and 3. Asterisks indicate time points at which cells could not be recovered for 3D segmentation. (A, B) Replicates 2 and 3 of median nectary time-lapse imaging over 72 h, showing volume heatmaps of segmented nectary epidermal cells and subepidermal nectary parenchyma cells. (C, D) Replicates 2 and 3 of lateral nectary time-lapse imaging over 72 h; at 60 and 72 h, lateral nectaries were segmented only in part (see Methods). Scale bars: 20 µm.

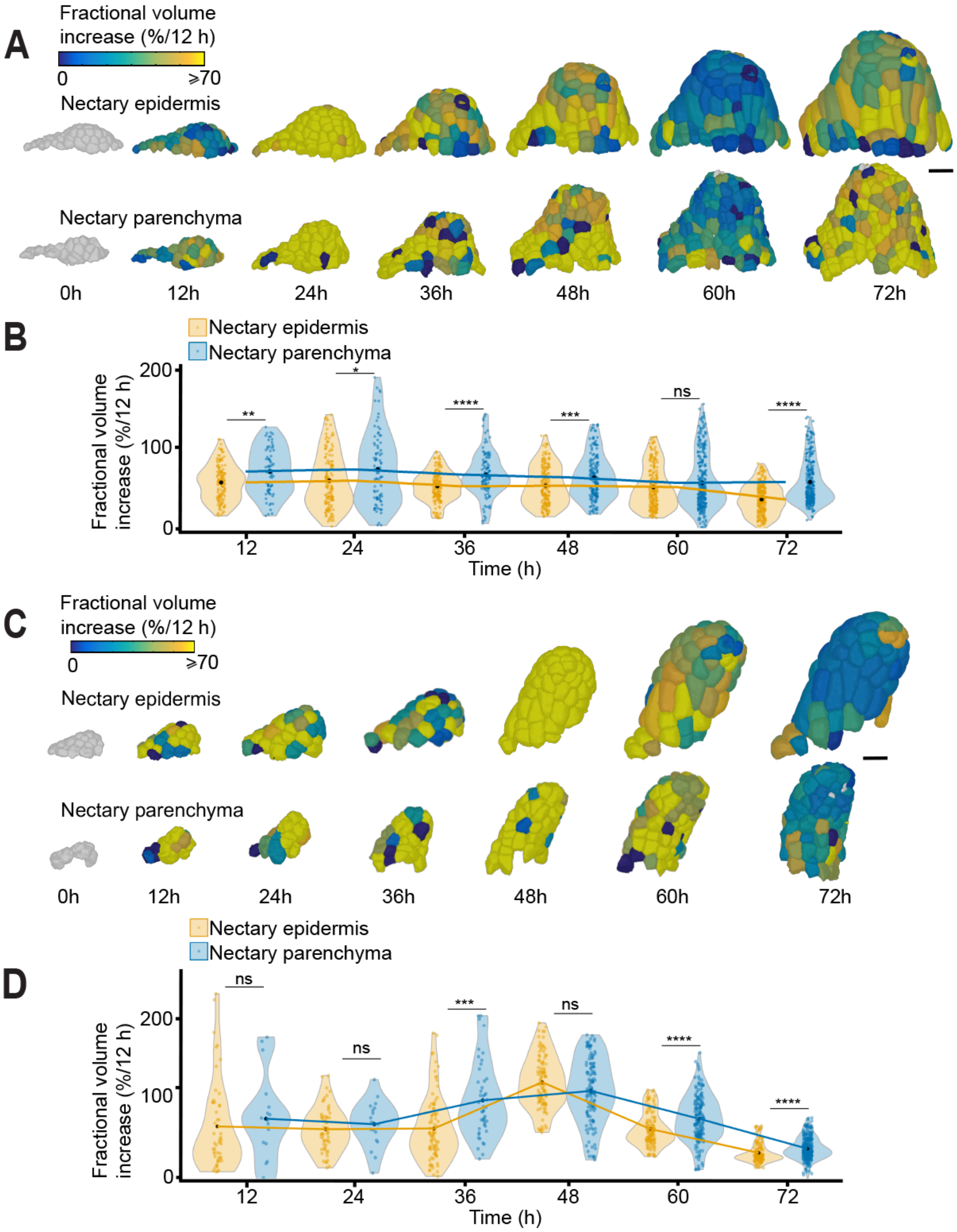


**Fig. S3. Fractional cell volume increase in lateral and median nectaries during development.** (A, B) Heatmaps of fractional cell volume increase (A) and violin plots summarizing their distribution (B) for lateral nectaries. (C, D) Heatmaps of fractional cell volume increase (C) and violin plots summarizing their distribution (D) for median nectaries. Heatmaps show a representative nectary; violin plots pool cells from the three biological replicates. Fractional volume increase was calculated as $100 \times (V_i - V_{i-1})/V_{i-1}$, where $V_i$ is the volume of a cell, or the summed volume of its daughter cells, at time point $i$ and consecutive time points are 12 h apart. The lateral nectary shows a broadly constant rate of volume increase throughout development, whereas the median nectary exhibits a distinct peak around 48 h. Statistical differences between the nectary epidermis and parenchyma were assessed using the Wilcoxon rank-sum test with Benjamini–Hochberg correction (* $p \leq 0.05$, ** $p \leq 0.01$, *** $p \leq 0.001$, **** $p \leq 0.0001$, ns, $p > 0.05$). Scale bars (A, C): 20 μm.

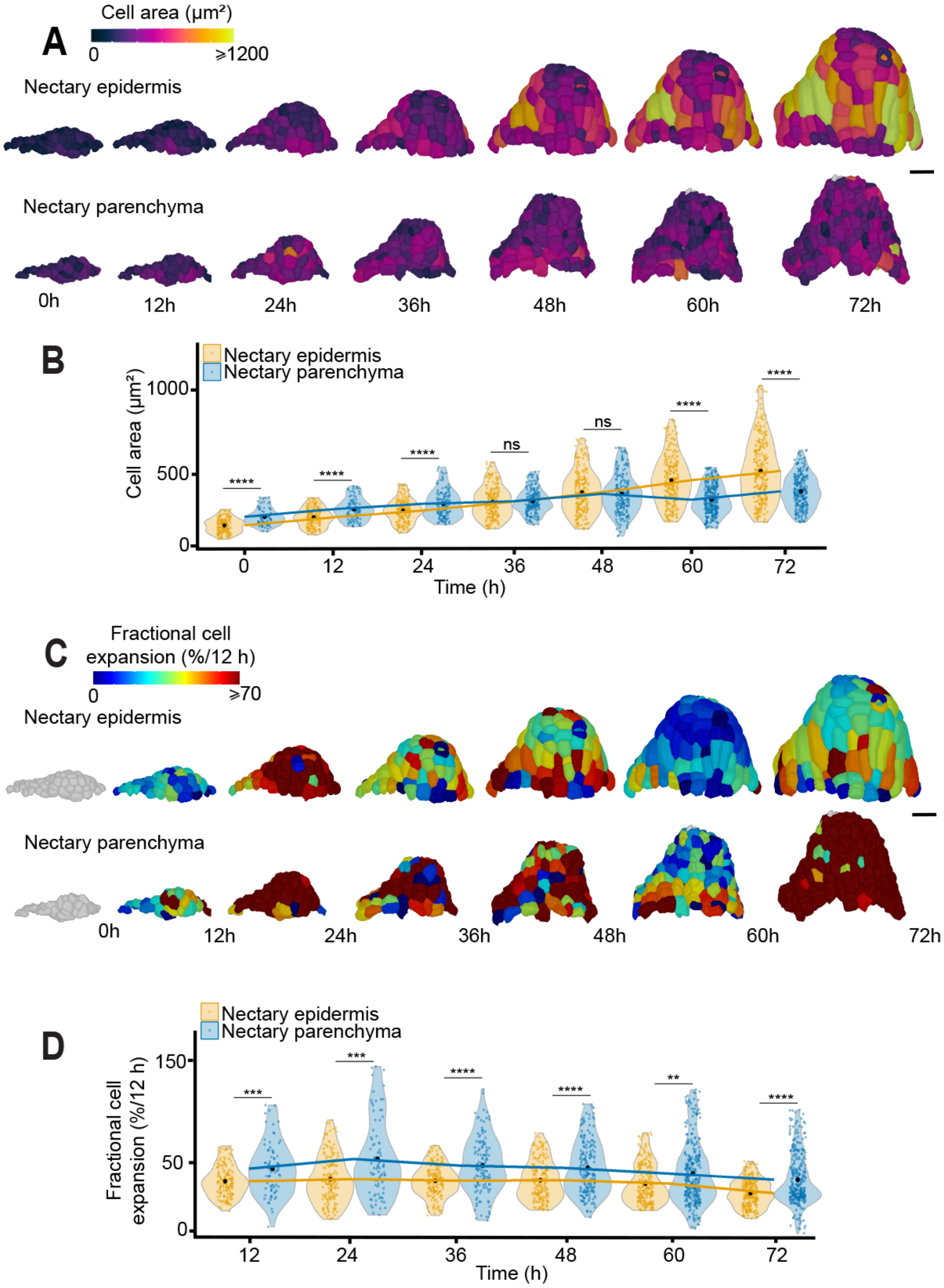


**Fig. S4. Cell area and fractional area expansion in the lateral nectary.** (A, B) Heatmaps of absolute cell surface area (A) and violin plots showing its distribution (B) for nectary epidermal and parenchyma cells. (C, D) Heatmaps of fractional cell area expansion (C) and violin plots showing its distribution (D) for nectary epidermal and parenchyma cells. Epidermal cells have smaller absolute areas than parenchyma cells during the first 24 h and larger areas by the end of the time course, whereas parenchyma cells show higher fractional area expansion throughout. Fractional cell area expansion was calculated as $100 \times (A_i - A_{i-1})/A_{i-1}$, where $A_i$ is the surface area of a cell, or the summed surface area of its daughter cells, at time point $i$ and consecutive time points are 12 h apart. Statistical differences between the nectary epidermis and parenchyma were assessed using the Wilcoxon rank-sum test with Benjamini–Hochberg correction (** $p \leq 0.01$, *** $p \leq 0.001$, **** $p \leq 0.0001$, ns, $p > 0.05$). Scale bars (A, C): 20 µm.

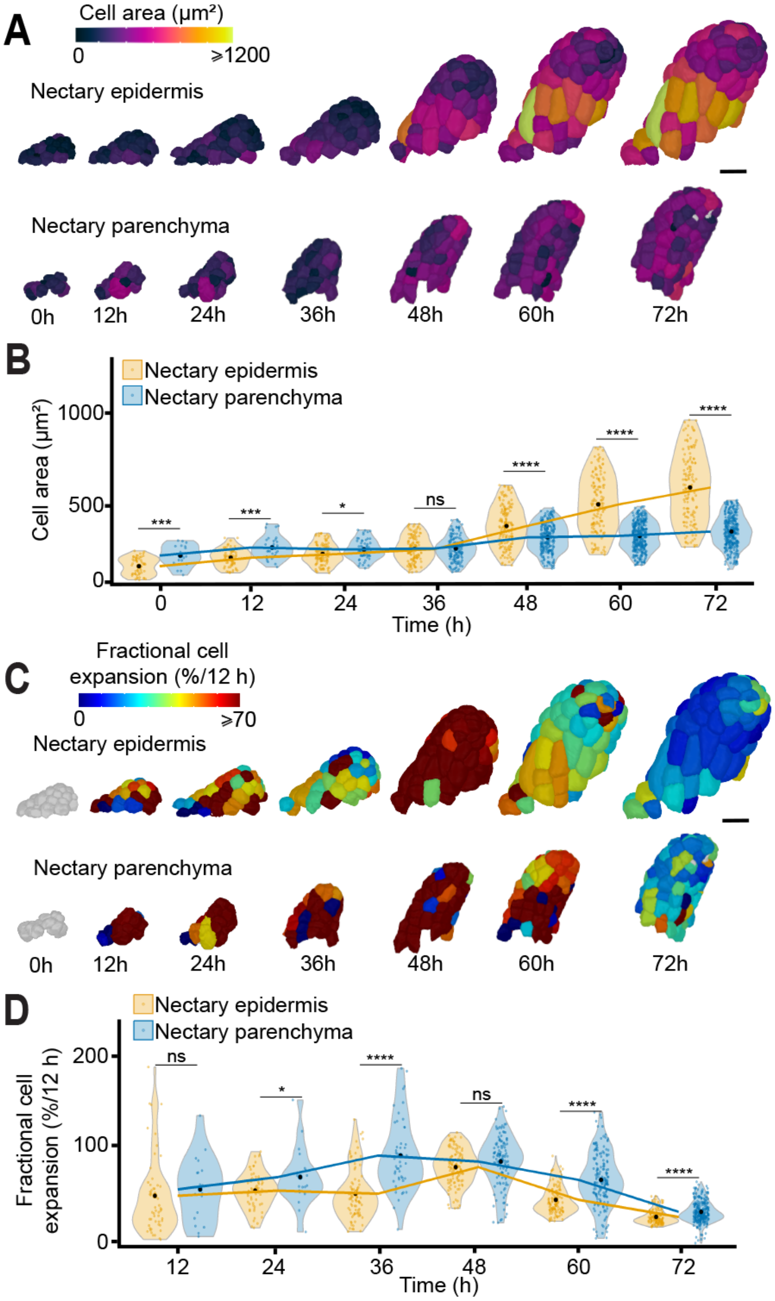


**Fig. S5. Cell area and fractional area expansion in the median nectary.** (A, B) Heatmaps of absolute cell surface area (A) and violin plots showing its distribution (B) for nectary epidermal and parenchyma cells. (C, D) Heatmaps of fractional cell area expansion (C) and violin plots showing its distribution (D) for nectary epidermal and parenchyma cells. Epidermal cells have smaller absolute areas than parenchyma cells during the first 24 h and larger areas by the end of the time course, whereas parenchyma cells show higher fractional area expansion at most intervals. Fractional cell area expansion was calculated as $100 \times (A_i - A_{i-1})/A_{i-1}$, where $A_i$ is the surface area of a cell, or the summed surface area of its daughter cells, at time point $i$ and consecutive time points are 12 h apart. Statistical differences between the nectary epidermis and parenchyma were assessed using the Wilcoxon rank-sum test with Benjamini–Hochberg correction (* $p \leq 0.05$, *** $p \leq 0.001$, **** $p \leq 0.0001$, ns, $p > 0.05$). Scale bars (A, C): 20 μm.

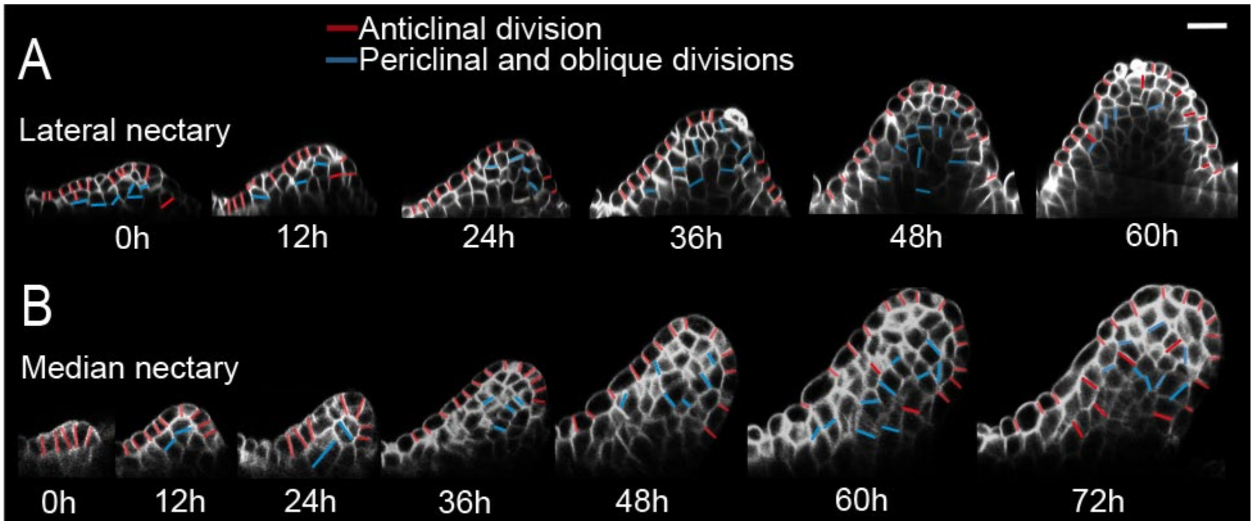


**Fig. S6. Orientation of cell divisions in lateral and median nectaries during development.** Anticlinal (red) and periclinal or oblique (blue) cell divisions are indicated for the nectary epidermis and parenchyma of lateral (A) and median (B) nectaries, on digital sections of representative time-lapse series (the lateral nectary is shown to 60 h). Scale bar: 20 µm.

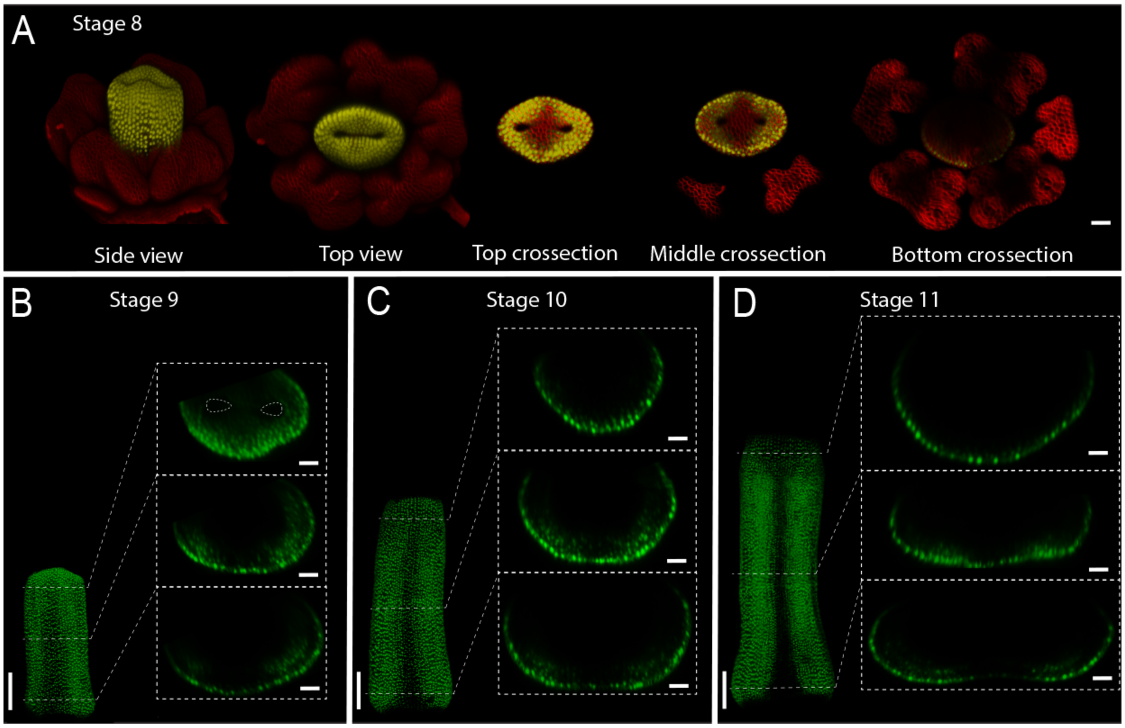


**Fig. S7. CRC accumulation in the carpel during flower development.** (A) Maximal projections of CRC::2xYPet signal (yellow) in stage 8 flowers, with optical cross-sections at the distal/top, middle, and proximal/bottom levels of the carpel along the proximo-distal axis. Cell walls stained with FM4-64 (red). CRC::2xYPet signal (green) at each carpel level is shown for floral stages 9 (B), 10 (C), and 11 (D). Dashed lines in (B) demarcate the carpel locules. Scale bars in (A) and cross-section insets of (B-D): 20 µm; scale bars in the longitudinal sections of (B-D): 50 µm.

### Supplementary Datasets

The Supplementary Datasets are publicly available at https://doi.org/10.5967/zjgq-vp66

Supplementary Dataset 1. Live imaging data of developing median nectaries.

Supplementary Dataset 2. Live imaging data of developing lateral nectaries.
